# Decoding B-Cell Malignancy Susceptibility Through Integrative 3D Epigenomics

**DOI:** 10.64898/2026.12.12.773537

**Authors:** Paula López-Martí, Teresa Robert-Finestra, Galina Medvedeva, Mireia Calsina, Joel Martinez-Miralles, Raúl de Haro-Blázquez, Laureano Tomás-Daza, Lucía Fanlo-Escudero, Andrea Nieto-Aliseda, Blanca Valero, Melanie Panarotto, Sandra Wittibschlager, Bjoern Chapuy, Davide Seruggia, Alfonso Valencia, Chris Wallace, Biola M. Javierre

## Abstract

Inherited risk for B-cell malignancies (BCM) maps largely to noncoding regions, yet causal variants, target genes and developmental contexts remain poorly understood. Here, we integrated a gene-regulatory roadmap of human B-cell differentiation with genome-wide association studies of seven BCM using epiCOGS, a framework we developed for functional fine-mapping and gene prioritization. Compared with standard fine-mapping, our approach identified 1.4-fold more high-confidence candidate variants, refined credible sets, and prioritized novel variants that were subsequently functionally validated. Candidate causal variants were highly enriched in active enhancers at the normal cellular counterparts, but also showed unexpected enrichment at earlier B-cell differentiation stages. We prioritized 840 protein-coding genes, including 89 druggable ones, with a mean variant-to-gene distance of 187 kb, revealing challenges of proximity-based assignment. Across BCM, independent candidate causal variants and regulatory mechanisms converged on shared target genes, uncovering cross-disease convergence beyond variant-level pleiotropy. Finally, intronic variants at the *ERG* locus implicated *ETS2*, *PSMG1*, and *HMGN1* as new candidate pediatric B-ALL susceptibility genes. Together, these findings illuminate the complex genetic architecture underlying BCM susceptibility and provide a foundation for its clinical translation.

## Introduction

BCM comprise diverse hematologic cancers, including acute and chronic leukemias, lymphomas, and myeloma^1^. They arise from B-lineage cells at distinct developmental stages and are classified according to their resemblance to their normal B-cell counterparts (NCC), spanning early B-cell progenitors to terminally differentiated plasma cells^2,3^ (**Fig. 1a**). Therefore, understanding regulatory programs across B-cell differentiation is essential to defining the biology of BCM.

**Fig. 1:**
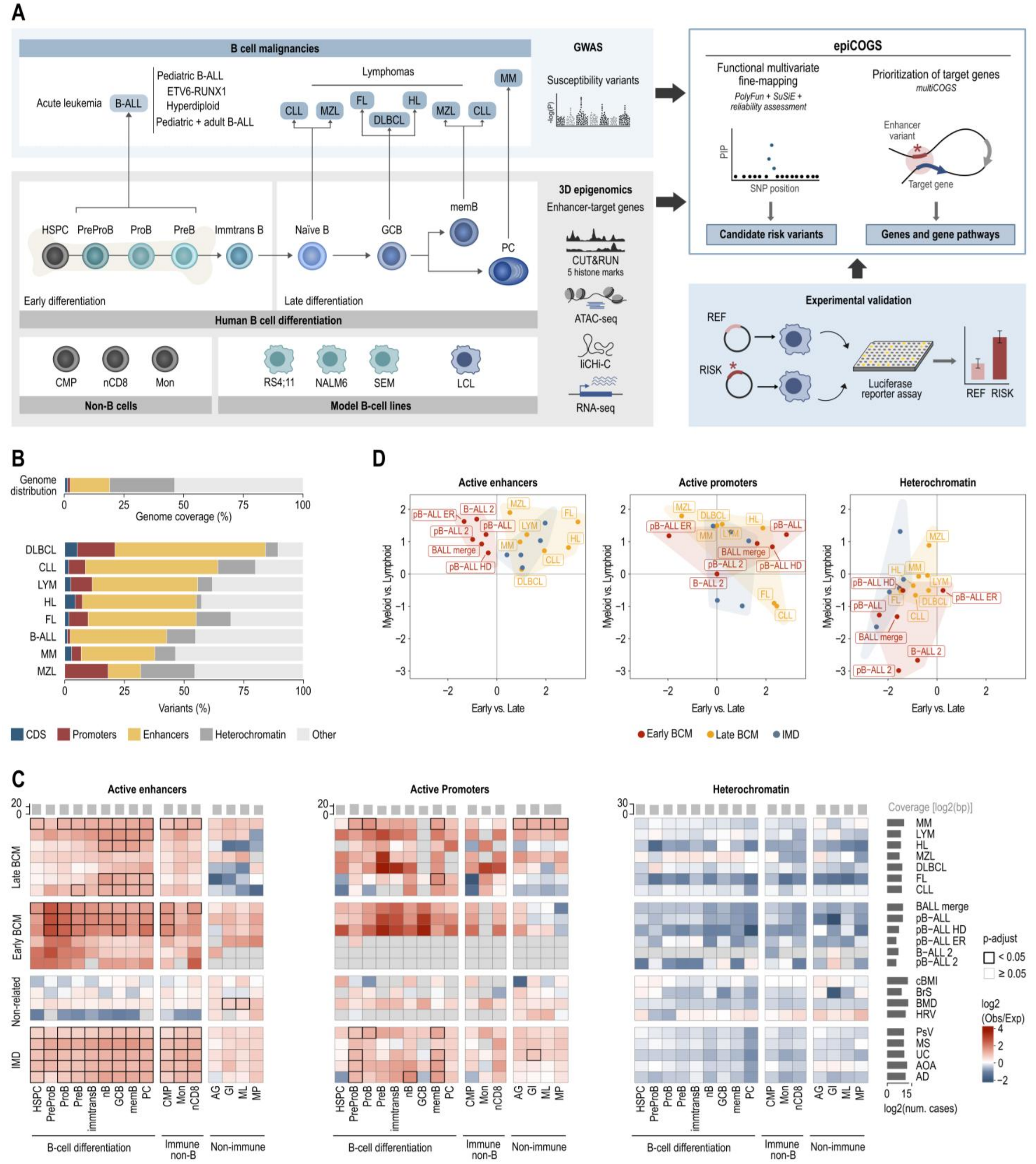
BCM susceptibility variants map preferentially to active B-cell enhancers. **(A)** Graphical abstract of our study exploring B-cell malignancy (BCM) susceptibility through integrative 3D epigenomics. We identified susceptibility variants associated with 7 BCMs using GWAS summary statistics. To identify enhancers and their target genes involved in B-cell differentiation, we used a healthy human B-cell differentiation roadmap comprising 9-cell subtypes and integrating extensive 3D epigenomic data (five histone marks by CUT&RUN, ATAC-seq, liCHi-C and RNA-seq)^23^. We also included non-B-cell control cells (CMP, Mon and nCD8) and model B-cell lines. To link susceptibility variants to their target genes and pathways, we developed epiCOGS, a computational framework that combines these datasets with GWAS summary statistics to identify candidate causal variants and prioritize their target genes and associated pathways. Importantly, experimental validation provides functional support for our computational predictions. REF, reference allele; RISK, risk allele; LCL, lymphoblastoid cell line. **(B)** Percentage of genome-wide significant risk variants (p-value < 5×10^-8^) associated with BCM that overlap B-cell functional annotations defined across the B-cell differentiation trajectory, from HSPCs to PC, and assigned on a hierarchical and mutually exclusive basis: coding sequences (CDS), promoters, enhancers or heterochromatin. The upper bar plot shows the genome-wide distribution of each annotation category. B-ALL include variants reported across the five compiled B-ALL GWAS datasets. **(C)** GREGOR enrichment analysis of GWAS variants across functional annotations. Suggestive variants (p-value < 1×10^-6^) were tested for enrichment in active enhancers, active promoters and heterochromatin regions defined across the B-cell trajectory (HSPC to PC), immune non-B cell populations, and non-immune cell types (AG, adrenal gland; GI; GI, gastrointestinal tract; ML, muscle leg fetal; MP, muscle psoas). Color represents the fold enrichment of observed *versus* expected variant count overlapping the functional annotation, on a logarithmic scale. Grey indicates enrichments not computed due to a lack of variants overlapping the given annotation. Outlined values indicate significant enrichment after Bonferroni correction (adjusted p-value < 0.05). Column bar plots represent the cell type genomic coverage of each annotation in log2(base pairs), whereas row bar plots indicate the log-transformed number of cases from the GWAS. cBMI, childhood body mass index; BrS, Brugada syndrome; BMD, bone mineral density; HRV, heart rate variability; PsV, psoriasis vulgaris; MS, multiple sclerosis; UC, ulcerative colitis; AD, atopic dermatitis; AOA, adult-onset asthma. **(D)** Fold change comparison of enrichment values based on lineage- and maturation state-specific annotations, for active enhancers, active promoters and heterochromatin. The x-axis represents the fold change in enrichment for late versus early cell states (late/early), whereas the y-axis represents the fold change in enrichment for lymphoid versus myeloid cell populations (lymphoid/myeloid). **(A-C)** B-cell acute lymphoblastic leukemia, B-ALL; chronic lymphocytic leukemia, CLL; marginal zone lymphoma, MZL; Hodgkin lymphoma, HL; follicular lymphoma, FL; diffuse large B-cell lymphoma, DLBCL; multiple myeloma, MM. Hematopoietic stem and progenitor cells, HSPCs; early B-cell progenitors, PreProB; progenitor B cells, ProB; precursor B cells, PreB; immature/transitional B cells; naïve B cells; germinal-center B cells, GCB; memory B cells, memB; plasma cells, PC; common myeloid progenitors, CMP; monocytes, Mon; naïve CD8⁺ T cells, nCD8.

Familial aggregation and twin studies support inherited susceptibility to BCM^4–6^, and genome-wide association studies (GWAS) have identified multiple risk loci for disease subtypes^7–15^. However, causal variants, target genes and developmental contexts remain unclear. This is largely because most risk variants lie in noncoding regions^16^, often within distal regulatory elements, such as enhancers, that control gene expression in a cell-type specific manner^17–19^. Identifying causal variants and mapping these to effector genes is challenging for any GWAS, since regulatory elements can act over long distances and bypass nearby genes, intronic variants may regulate genes other than their host genes, and regulatory relationships are many-to-many and developmentally dynamic^20,21^. In BCM, systematic mapping has been limited by the scarcity of healthy human B-cell progenitors and precursors and by the limited applicability of mouse data^22^. Therefore, the mechanisms linking inherited variation to BCM remain incompletely understood.

As a first step towards addressing this gap, we generated an *in vivo* gene-regulatory roadmap of human B-cell differentiation^23^. It spans nine B-lineage stages, including hematopoietic stem and progenitor cells, early B-cell progenitors, progenitor B-cells, precursor B-cells, immature/transitional B-cells, naïve B-cells, germinal center B-cells, memory B-cells, and plasma cells, as well as common myeloid progenitors, monocytes, and naïve CD8^+^ T cells as controls (**Fig. 1a**). We profiled five histone modifications by CUT&RUN, chromatin accessibility by ATAC-seq, gene expression by RNA-seq, and promoter contacts using our recently developed low-input capture Hi-C (liCHi-C)^24,25^. These data allowed us to define regulatory elements and characterize their activity states along the human B-cell trajectory, linking nearly half a million enhancers to candidate target genes.

In this study, we develop the epiCOGS framework to integrate this 3D epigenomics roadmap with GWAS data across seven BCMs to investigate the molecular mechanisms underlying inherited susceptibility. Specifically, we assess how incorporating epigenetic and chromatin interaction data improves variant fine-mapping and gene prioritization, and identify and functionally validate candidate causal variants and genes associated with BCM predisposition. We further demonstrate how epiCOGS leverages allelic heterogeneity to identify disease-associated genes even when individual variant signals are modest, a particularly valuable feature for moderately powered GWAS or loci with extensive LD. Finally, we show that inherited susceptibility can act through regulatory programs active at developmental stages preceding the candidate NCC, highlight the limitations of proximity-based variant-to-gene assignment, and uncover how independent candidate causal variants and distinct regulatory mechanisms converge on shared susceptibility genes across BCMs, thereby extending the concept of pleiotropy beyond individual variants to the gene level.

## Results

### Active B-cell Enhancers Are Hotspots of BCM Risk Variants

To dissect the genetic architecture of BCM susceptibility, we integrated our recently developed B-cell differentiation roadmap with 12 GWAS datasets spanning seven BCM types, encompassing early-stage malignancies, including B-cell acute lymphoblastic leukemia (B-ALL), and later-stage malignancies, including chronic lymphocytic leukemia (CLL), marginal zone lymphoma (MZL), Hodgkin lymphoma (HL), follicular lymphoma (FL), diffuse large B-cell lymphoma (DLBCL) and multiple myeloma (MM). We additionally incorporated publicly available lymphoma GWAS data from the UK Biobank (**Fig. 1a**; **Supplementary Fig. 1a-c**).

As an initial assessment, we intersected genome-wide significant BCM risk variants with the chromatin states across B-cell differentiation, revealing that BCM-associated variants preferentially mapped to B-cell enhancers and, to a lesser extent, promoters and coding regions (**Fig. 1b**). To assess significance and cell-type specificity of these observations, we applied the GREGOR algorithm^26^ to the BCM datasets presented above, as well as five immune-mediated diseases (IMD) and four non-hematopoietic traits as controls. Specifically, we found the strongest and most cell-specific significant enrichment in active enhancers (defined by H3K27ac and H3K4me1 overlapping accessible chromatin) in populations consistent with each disease’s presumed NCC (**Fig. 1c**). HL risk variants, for example, were enriched in naïve, germinal center B-cells, and memory B-cell enhancers^27^, but not in early progenitors or plasma cells. Risk variants tended to be depleted from active enhancers in unrelated tissues as well as from non-regulatory regions like heterochromatin. Active promoters showed weaker cell-type specificity, while primed enhancers (H3K4me1 with accessible chromatin) and poised enhancers (H3K4me1 and H3K27me3 with accessible chromatin) produced weaker and less specific patterns (**Supplementary Fig. 2a**).

These observations suggest that BCM risk variants are preferentially enriched within candidate NCC-specific regulatory elements, particularly active enhancers. To further investigate this pattern, we classified regulatory elements by lineage (lymphoid versus myeloid) and developmental specificity (early versus late hematopoiesis) and evaluate their variant enrichment. Across diseases, active enhancers most accurately captured both the lineage and differentiation state of the corresponding BCM, and more clearly stratified traits according to the similarity of their putative NCC (**Fig. 1d**; **Supplementary Fig. 2b**).

Furthermore, we compared our multi-omic regulatory annotations with commonly used approaches based on individual epigenetic marks or chromatin accessibility alone. Although H3K27ac and ATAC-seq peaks showed broadly similar variant enrichment patterns, the use of active enhancer annotations derived from multiple epigenetic layers improved the accuracy of identifying BCM lineage and developmental-stage specificity (**Supplementary Fig. 2c, d**).

### EpiCOGS: a Computational Framework for Multivariate Functional Fine-mapping and Gene Prioritization

Given the observed enrichment of BCM risk variants in B-cell regulatory elements, we reasoned that integrating epigenomic annotations with chromatin contacts could improve fine-mapping and help to identify target genes and relevant cellular contexts. To this end, we developed the epiCOGS computational framework, building on our previously developed Capture Hi-C Omnibus Gene Score (COGS) tool^28,29^ and its recent extension multiCOGS^30^. The fine-mapping component of the framework combines PolyFun^31^ and SuSiE^32,33^ to estimate functionally informed prior probabilities and identify candidate causal variants, respectively, accounting for multiple causal variants within each linkage disequilibrium (LD) block. It also includes an assessment of fine-mapping reliability, with more conservative approaches, such as Wakefield’s approximate Bayes factor (ABF), applied to LD blocks with lower-confidence results. The resulting posterior inclusion probabilities (PIP) are then integrated with cell-type-specific chromatin interactions, promoter annotations, and coding annotations within the multiCOGS Bayesian framework to prioritize candidate target genes (**Fig. 1a**; **Supplementary Fig. 3a, b**; **Methods**). Evidence from variants linked to each gene is aggregated into a COGS score ranging from 0 to 1, which reflects the strength of evidence for a gene-trait association in each cellular context. This framework is intended to generate biologically informed hypotheses from GWAS rather than provide a definitive catalogue of risk variants and causal genes, and is freely available on Github.

### Expanding and Refining the Landscape of Candidate Causal Risk Variants in BCM

We first assessed multivariate functional fine-mapping using our B-cell differentiation roadmap. Functional annotations included coding regions, promoters and enhancers annotated across B-cell differentiation, and promoter-interacting regions from the putative NCC. We compared these results with standard fine-mapping, which uses no functional priors. Across all BCM GWAS datasets (**Supplementary Fig. 1b**), functional fine-mapping identified 80 high-confidence causal variants (PIP > 0.5), a 1.4-fold increase over standard fine-mapping, while reducing the number of low-confidence variants, although improvements were smaller in less-powered GWAS (**Fig. 2a, b**; **Supplementary Fig. 1b, 3c, 3d**; **Supplementary Data 1**). Furthermore, functional fine-mapping improved the resolution of 90% credible sets, hereafter referred to as credible sets, reducing their average size from 15.43 to 10.76 variants (**Fig. 2c**; **Supplementary Fig. 3e**). As expected, prioritized candidate variants were preferentially located in the functional annotations that were used to inform fine-mapping, including coding sequences, active promoters and enhancers (66% versus 33% with standard fine-mapping), as well as promoter-interacting regions (45% versus 32%) (**Fig. 2d, e**; **Supplementary Fig. 3f, g**). For example, functional fine-mapping narrowed the MM-associated 18q21 credible set from 21 to 6 variants, including rs35188212 (PIP = 0.46) and rs17025894 (PIP = 0.39), both overlapping plasma cell enhancers, the putative NCC of MM (**Fig. 2f**). At a lymphoma-associated locus between *KDM4C* and *GLDC*, it resolved an otherwise unresolved credible set into four candidate variants, including rs1094039 (PIP = 0.65) and rs1658955 (PIP = 0.24), both overlapping germinal center B-cell enhancers (**Supplementary Fig. 4a**).

**Fig. 2:**
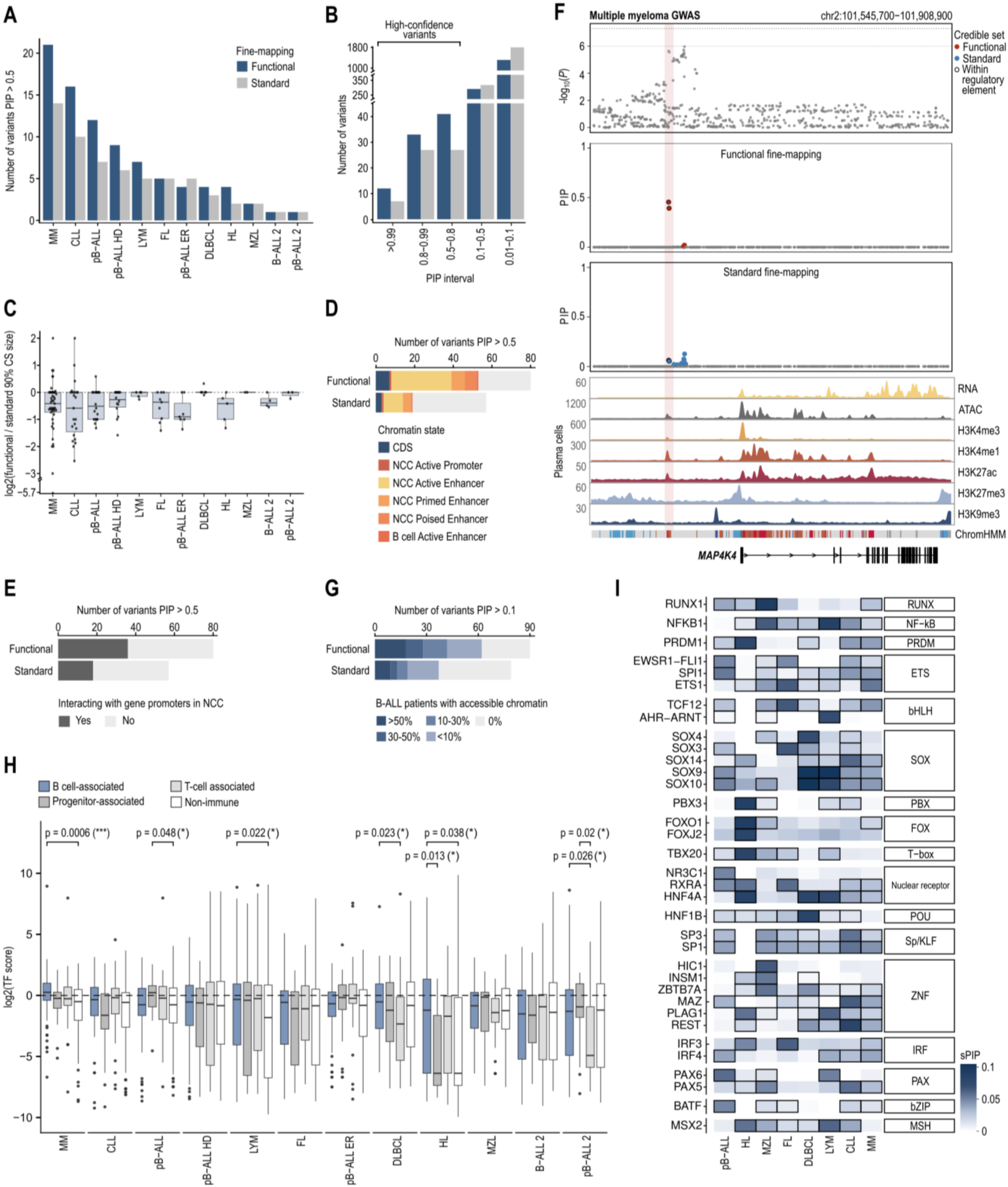
A broader and more refined map of candidate causal risk variants in BCM. **(A)** Number of high-confidence variants (PIP > 0.5) identified for each GWAS dataset across LD blocks with a suggestive association signal (P < 10^-6^). Blue and grey represent functionally informed and standard fine-mapping, respectively. **(B)** Distribution of fine-mapped variants by PIP interval across all GWAS datasets. **(C)** Reduction of credible set (CS) size in functional vs. standard fine-mapping. **(D)** Distribution of high-confidence variants overlapping functional annotations used for fine-mapping across all BCMs, comparing functional and standard fine-mapping. **(E)** Distribution of high-confidence variants overlapping promoter-interacting regions identified by liCHi-C in the NCC across all BCMs, comparing functional and standard fine-mapping. **(F)** Example of improved fine-mapping resolution following functional fine-mapping at the MAP4K4 locus in the MM GWAS. Regional association and PIP plots are shown for functional (**top**) and standard (**bottom**) fine-mapping. Variants included in a credible set are highlighted in red, while those not included are shown in grey. Black borders indicate variants overlapping B-cell regulatory elements. The regulatory landscape of plasma cells is shown, including RNA expression, open chromatin, histone modifications and ChromHMM states (see **Supplementary** Fig. 1c for the legend). **(G)** Distribution of unique variants with PIP > 0.1 identified across all B-ALL GWAS that overlap ATAC-seq peaks identified in a cohort of 156 B-ALL patients^34^, comparing functional and standard fine-mapping. **(H)** TF scores (observed/expected) for representative TFs from distinct cell types, including B-cells (blue), progenitor cells (dark grey), T-cells (light grey) and non-immune cell types (white). Statistical comparisons of B-cell-associated TFs and progenitor cell-associated TFs against all other groups were performed using two-tailed Wilcoxon rank-sum tests. Only significant p-values are displayed. **(I)** Heatmap showing the normalized summed PIP (sPIP) for TF motif disruption across BCM datasets. For each TF, sPIP was normalized to the total sPIP within the corresponding BCM dataset. The five TFs with the highest sPIP and a TF score > 1 are shown for each dataset. TFs are grouped by family according to the JASPAR database. Black borders highlight TFs with a TF score > 1.

**Fig. 3:**
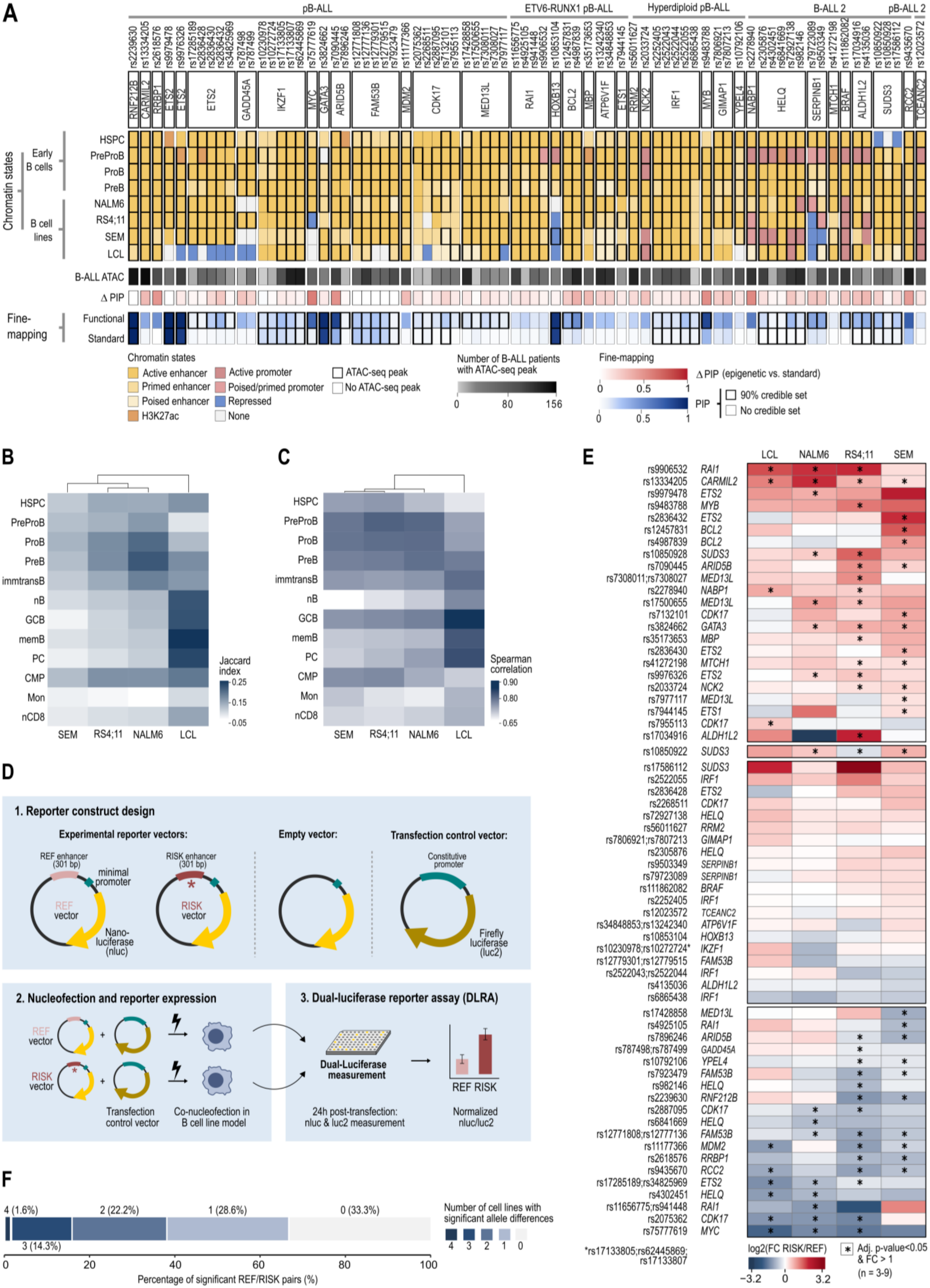
Functional validation reveals allele-specific regulatory effects of candidate causal risk variants. **(A)** Characterization of 76 B-ALL fine-mapped variants selected for Dual Luciferase Reporter Assay (DLRA) validation. Variants are grouped by their 36 independent association signals, with one prioritized target gene indicated for each group. The corresponding GWAS dataset is indicated above each group. The upper heatmap shows chromatin states across early B-cell differentiation and the characterized model cell lines, with outlined cells indicate overlap with open chromatin. The middle heatmap shows the number of patients (n = 156) with ATAC-seq peaks overlapping each variant. The lower heatmaps shows fine-mapping results: the red scale represents the difference (delta) in PIP between functional and standard fine-mapping, while the blue scale show PIP values obtained from functional (**top**) and standard (**bottom**) fine-mapping, with outlined cells indicating inclusion in a credible set. **(B-C)** Multi-omic characterization of B-cell model cell lines presented in **Supplementary** Fig. 1A, including three B-ALL cell lines (RS4;11, SEM and NALM6) and lymphoblastoid cell lines (LCLs), which serve as models of early and later stages of B-cell differentiation, respectively. **(B)** Jaccard Index of active enhancers interacting with gene promoters identified across the B-cell populations and the studied cell lines. **(C)** Pearson correlation of TF expression between the B-cell populations and the selected cell lines. **(D)** Overview of the DLRA workflow. (1) Reference (REF) and RISK reporter constructs containing the candidate enhancer sequence upstream of a minimal promoter were generated together with a constitutive Firefly luciferase control vector. (2) REF or RISK reporter vectors were co-nucleofected with the control vector into B-cell lines. (3) Luciferase activity was measured 24 h after nucleofection, and Nanoluciferase activity was normalized to Firefly-luciferase activity to compare enhancer activity between REF and RISK alleles. **(E)** Heatmap showing DLRA results for 63 REF/RISK variant pairs across four cell lines (LCL, NALM6, RS4;11 and SEM). Color indicates the log2 fold change in normalized luciferase activity between RISK and REF alleles. Variants are clustered by their RISK/REF fold changes across cell lines and labelled with one candidate target gene. Asterisks indicate significant differences (Benjamini-Hochberg-adjusted p-value ≤ 0.05, two-tailed t-test with unequal variances) and enhancer activity above the empty-vector control in at least one of the alleles. n = 6-9 for LCL and NALM6 and n = 3-6 for RS4;11 and SEM. **(F)** Percentage of REF/RISK variant pairs showing differential activity for 0 to 4 cell lines.

As variants may also exert their effects on malignant cells rather than exclusively in their NCC, we intersected B-ALL functionally fine-mapped variants with external ATAC-seq data from 156 B-ALL patients^34^. Among variants with PIP > 0.1, 69% overlapped accessible chromatin in at least one patient (**Fig. 2g**; **Supplementary Fig. 4b**). Most of these variants also mapped to regulatory regions active in precursor B-cells, the likely B-ALL NCC, suggesting conservation of regulatory features of inherited risk in leukemia (**Supplementary Fig. 4c**).

Finally, we assessed the potential regulatory impact of prioritized candidate variants by exploring predicted alterations in transcription factor (TF) binding through TF motif disruption analysis. To prioritize the most relevant disrupted TF, we assigned a score for each TF based on the sum of PIP of variants predicted to create or disrupt its binding motif, normalized by motif frequency. By comparing these scores across sets of TF markers of different tissues and cell populations, we found that B-cell TF scored more highly than TF from unrelated lineages (**Fig. 2h**). Among the TF motifs accumulating the highest proportion of PIP, we identified TF with well-established roles in B-cell development and BCM, including PAX5, ETS1, SPI1, RUNX1, PRDM1, BATF, TCF12, and SOX9 (**Fig. 2i**; **Supplementary Data 2**), supporting the potential regulatory impact of prioritized variants.

### Functional Validation Demonstrates the Regulatory Effects of Prioritized Candidate Causal Variants

To characterize the transcriptional effects of the identified risk variants and evaluate the performance of functional fine-mapping, we performed orthogonal functional validation using dual luciferase reporter assays (DLRA). We selected 76 B-ALL variants with PIP > 0.05 according to functional fine-mapping that overlapped accessible active enhancers in hematopoietic stem/progenitor cells or precursor B-cells, candidate B-ALL NCC (**Fig. 3a**; **Supplementary Data 3**). These represented 36 independent association signals, 19 of which identified as credible sets. Notably, the selection included variants from six credible sets identified exclusively by functional fine-mapping, as well as nine variants whose prioritization was improved by functional annotations (PIP > 0.2 versus PIP < 0.05 with standard fine-mapping).

Because primary human B-cell precursors are difficult to expand *in vitro* and genetically manipulate, we used three B-ALL cell lines (NALM6, RS4;11, and SEM) and four lymphoblastoid cell lines (LCLs) as models of early and late B-cell populations. As in the gene-regulatory roadmap of human B-cell differentiation^23^, enhancers and candidate target genes were identified by profiling five histone modifications, accessibility, promoter interactions, and gene expression using CUT&RUN, ATAC-seq, liCHi-C, and RNA-seq (**Fig. 1a**; **Supplementary Fig. 1a**; **Supplementary Data 4**). Both enhancer landscapes and TF expression in B-ALL lines more closely resembled primary B-cell progenitors and precursors, whereas LCLs more closely resembled germinal center B-cells and plasma-cells (**Fig. 3b-c**; **Supplementary Fig. 5a, b**), suggesting B-ALL lines as the best models for validation.

Specifically, we tested 63 pairs of constructs carrying risk or reference alleles, spanning 150 bp upstream and downstream of each variant, with neighboring variants within 150 bp combined in the same construct (**Fig. 3d**). After validating enhancer activity in 82.5% of construct pairs (**Supplementary Fig. 5c**), we assessed allele-specific differences between risk and reference alleles. Significant differences in transcriptional activity were detected in 43 of 63 risk/reference allele pairs (68.3%), with risk alleles showing reduced or increased enhancer activity in 44% and 53% of cases, respectively (**Fig. 3e, f**; **Supplementary Fig. 5d, e**). Overall, 26 out of the 36 association signals (72%) showed significant differences in at least one cell type, including 4 of the 6 newly identified credible sets in this study and 7 of 9 variants with substantially higher PIP under epiCOGS.

### Discovery of Candidate Genes and Gene Pathways Driving Susceptibility to BCM

After identifying and functionally validating risk variants, we explored gene prioritization results from epiCOGS. Across all BCM datasets, encompassing 173 credible sets, we identified 840 protein-coding and 321 noncoding candidate genes with COGS score > 0.5, including 224 and 73 high-confidence candidates (COGS score > 0.9), respectively (**Fig. 4a**; **Supplementary Data 5**). Alongside previously established BCM susceptibility genes, such as *ARID5B*, *GATA3*, *IKZF1*, and *CDKN2A* in B-ALL^15^; *CASP8*, *IRF4*, *IRF8*, and *BCL2* in CLL^35^; *IRF4*, *MYC*, *KLF2*, and *PRDM1* in MM^36^; *ETS1*, *BCL2*, and *MYC* in FL^11^; *IL13* and *GATA3* in HL^9^; and *MYC* and *CD86* in DLBCL^10,37^, the framework also prioritized novel candidate genes. To further evaluate their biological relevance, we integrated evidence from multiple data sources (**Supplementary Fig. 6a**).

**Fig. 4:**
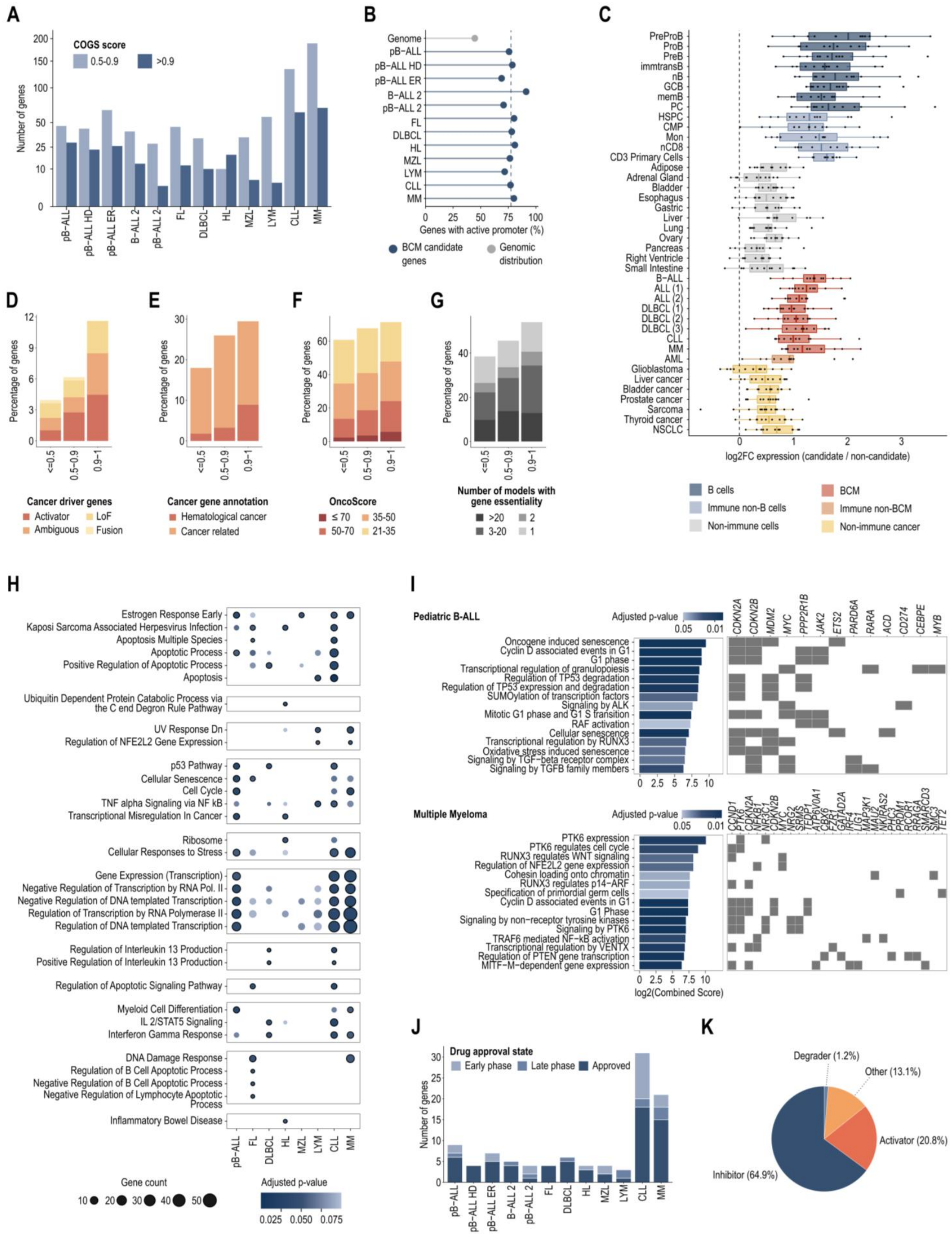
Identifying the genes and pathways underlying BCM susceptibility. **(A)** Number of prioritized genes for each GWAS dataset by COGS score. **(B)** Percentage of candidate protein-coding genes with an epigenetically active promoter in at least one cell type across B-cell trajectory. The genome-wide percentage is shown in grey. Dashed line indicates the mean value across datasets. **(C)** Fold change (FC) in mean expression (expressed as log2FC of TPM values) between candidate vs. non-candidate genes across primary cells and tissues, including B-cells (dark blue), immune non-B-cells (light blue), non-immune tissues (grey), BCMs (red), immune non-B-cell cancers (orange), and non-immune cancers (yellow) transcriptomics datasets. **(D)** Percentage of cancer driver genes and their mode of action according to the Cell Model Passport, stratified by COGS score. Loss of function, LoF. **(E)** Percentage of genes associated with cancer and hematological malignancies according to OncoEnrichR, stratified by COGS score. **(F)** Distribution of OncoScore values by COGS score. **(G)** Distribution of genes according to the number of BCM cell models in which they are classified as essential (loss-of-function score <-1), according to DepMap. **(H)** Top five enriched terms for candidate genes of each GWAS dataset across KEGG, Gene Ontology (GO), Reactome, and Molecular Signatures Database (MSigDB) resources. Dot size represents the number of candidate genes contributing to each term, and color indicates the False Discovery Rate (FDR)-adjusted p-value. Black outlines indicate significant enrichment (adjusted p-value < 0.05). **(I)** Top 15 enriched Reactome pathways for the pB-ALL and MM datasets. Barplots color indicates FDR-adjusted p-value, and the y-axis represents the combined enrichment score provided by Enrichr (log₂-transformed). Heatmaps on the right show the candidate genes contributing to the enrichment of each pathway. **(J)** Number of candidate genes with drug associations reported in Open Targets Platform across GWAS datasets, stratified by drug approval status. **(K)** Distribution of drugs targeting BCM candidate genes according to their mechanism of action.

First, we assessed the regulatory activity and expression of candidate genes across healthy B-cell populations. Consistent with enrichment of BCM risk variants in active regulatory elements, an average of 77% of prioritized genes per GWAS dataset had an active promoter in at least one B-cell differentiation stage, compared with 45% of genes genome-wide (**Fig. 4b**). Candidate protein-coding genes were also more highly expressed in B-cells than non-prioritized genes in the same LD blocks (fold change = 3.88; **Fig. 4c**; **Supplementary Fig. 6b-c**). This difference was weaker in other immune populations and less pronounced in non-immune tissues. In BCMs, candidate genes were also more highly expressed than neighboring non-prioritized genes, with an overall larger expression difference in hematologic than in non-hematologic malignancies, supporting the potential relevance of candidate genes in both healthy and malignant B-cell contexts (**Fig. 4c**).

Second, we compared the cancer relevance of genes compared with non-prioritized genes in the same LD blocks using three independent cancer-gene resources. Prioritized genes were enriched for: i) cancer drivers in Cell Model Passport^38^ (8% vs 4%; OR = 2, p-value = 8×10^-6^), mostly oncogenic activators (**Fig. 4d**; **Supplementary Fig. 6d**); ii) for cancer associations in OncoEnrichR^39^ (27% vs 18%; OR = 1.7, p-value = 3×10^-9^), particularly hematologic malignancies (**Fig. 4e**; **Supplementary Fig. 6e**); and iii) for literature-based cancer links in OncoEnrichR^39^ (OR = 1.4, p-value = 1×10^-5^; **Fig. 4f**; **Supplementary Fig. 6f**). By integrating these three resources, 15%, 36% and 20% of candidates were classified as high-, medium-, and low-confidence cancer genes respectively (**Supplementary Fig. 6g**; **Supplementary Data 6**). We also assessed gene essentiality using CRISPR-knockout dependency data^40^. In at least one hematologic cancer cell line, 48% of candidate genes were essential (loss-of-fitness score <-1), versus 38% of non-prioritized genes in the same LD blocks (OR = 1.5, p-value = 3×10^-7^; **Fig. 4g**; **Supplementary Fig. 6h**).

Finally, pathway enrichment analysis of prioritized genes revealed strong enrichment for pathways central to B-cell development and malignant transformation, including p53-mediated DNA damage response, cell cycle regulation, transcriptional regulation, and apoptosis signaling pathways (**Fig. 4h-i**; **Supplementary Fig. 6i**). Other enriched processes included ubiquitin-dependent proteolysis via C-end degron recognition as well as regulation of *NFE2L2* gene and interferon-γ signaling, whose contribution to inherited BCM susceptibility remains less understood and warrants further investigation (**Supplementary Data 7**).

### Unlocking Therapeutic Opportunities in BCM

After gene prioritization, we explored their translational relevance as possible therapeutic targets by assessing their pharmacological tractability and existing drug associations. Of the 840 protein-coding candidates, 89 were known drug targets according to Open Targets Platform, with associated 489 drugs, predominantly inhibitors. Among these genes, 59 genes were targeted by approved drugs, whereas 30 were under clinical development (**Fig. 4j-k**; **Supplementary Data 8**).

Importantly, several of these targets are already being investigated or used therapeutically in other malignancies. *SPHK2*, for example, was prioritized in both DLBCL and CLL. Its inhibitor ABC294640 (Opaganib/Yeliva®) has been evaluated in clinical studies involving hematologic malignancies, including DLBLC and MM (ClinicalTrials.gov: NCT02229981 and NCT02757326), providing a rationale for further investigate *SPHK2* pathway in CLL.

### EpiCOGS Aggregates Variant-Level Evidence to Gene Prioritization Beyond high-confidence causal variants

A key advantage of epiCOGS is its ability to aggregate evidence across multiple variants linked to a gene, rather than prioritizing targets based on individual high-PIP variants. This prevents indiscriminate prioritization of genes contacted by candidate variants, which is particularly important given that liCHi-C data showed that each variant contacted an average of 2.62 genes (**Fig 5a**). Instead, epiCOGS prioritized contacted genes in only 34% of gene–variant assignments (PIP > 0.05), concentrating evidence on a subset of these (**Supplementary Fig. 7a**).

**Fig. 5:**
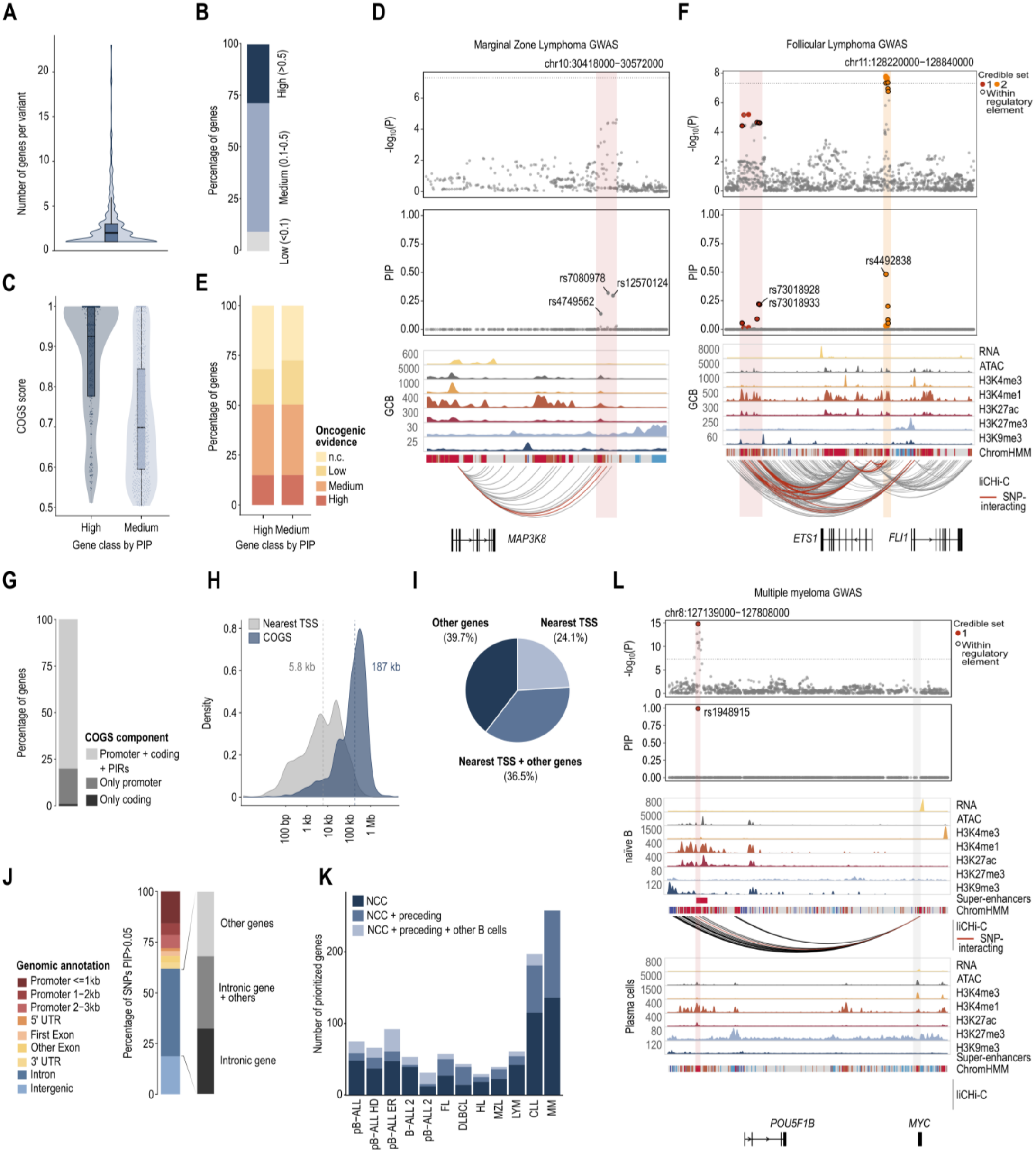
Decoding risk variant-gene mechanisms underlying BCM. **(A)** Distribution of the number of prioritized genes associated with each variant (PIP > 0.05). **(B)** Percentage of prioritized genes classified by the maximum PIP of their associated variants as low-PIP (< 0.1), medium-PIP (0.1 ≤ PIP < 0.5), or high-PIP (≥ 0.5) genes. **(C)** Distribution of COGS scores for genes associated with high- versus medium-PIP variants. **(D)** Regional association and PIP plots for the *MAP3K8* locus in MZL with its regulatory landscape in germinal-center B-cells according to RNA, open chromatin, histone modifications, ChromHMM states (see **Supplementary** Fig. 1c for legend) and liCHi-C data. **(E)** Oncogenic evidence for genes interacting with high- versus medium-PIP variants. Not classified, n.c. **(F)** Regional association and PIP plots for the *ETS1* locus in FL with its regulatory landscape in germinal-center B-cells according to RNA, open chromatin, histone modifications, ChromHMM states (see **Supplementary** Fig. 1c for legend) and liCHi-C data. **(G)** Distribution of genes according to the COGS component contributing to their prioritization, including genes prioritized by coding variants alone, promoter variants alone, or a combination of coding, promoter, and promoter-interacting region (PIR) variants. **(H)** Density distribution of genomic distances between variants and TSS. Grey indicates the distance to the nearest protein-coding gene TSS, whereas blue indicates the distance to the TSS of the epiCOGS target gene. Vertical dashed lines denote median distances for each distribution. **(I)** Pie chart showing the proportion of variants whose epiCOGS target genes correspond to the nearest protein-coding gene only, the nearest gene plus additional genes, or exclusively genes other than the nearest gene. **(J)** Distribution of variants according to their genomic annotation (**left**). Intronic variants further classified according to their epiCOGS target genes (**right**): variants targeting the intronic gene only, the intronic gene and additional genes, or exclusively genes other than the intronic gene. **(K)** Number of prioritized genes according to the B-cell population included in COGS, hierarchically classified into three categories: genes prioritized using the NCC alone, genes prioritized using the NCC and additional preceding cell types were included (NCC + preceding), and genes requiring the full B-cell differentiation trajectory for prioritization (NCC + preceding + other B-cells). **(L)** Regional association and PIP plots for the *MYC* locus in MM with its regulatory landscape in naïve B-cells and plasma cells according to RNA, open chromatin, histone modifications, ChromHMM states (see **Supplementary** Fig. 1c for legend) and liCHi-C data. Variants included in a credible set are highlighted in color, while those not included are shown in grey. Black borders indicate variants overlapping B-cell regulatory elements.

Aggregating evidence across variants also enables gene prioritization without high-confidence causal variants, a common challenge in moderately powered GWAS, loci with extensive LD and complex regulatory landscapes. Indeed, only 29% of prioritized genes were linked to at least one high-confidence variant (PIP > 0.5), whereas most were supported by moderated statistical confidence, mainly involving medium-PIP variants (0.1–0.5) (**Fig 5b**). Although these genes generally had lower COGS scores, 17% achieved high-confidence scores (> 0.9), showing that weaker individual signals can yield strong gene-level evidence (**Fig 5c**). Examples include *NFKB1* in MM (COGS score = 0.96; maximum PIP = 0.19; **Supplementary Fig. 7b**), *KLF2* in CLL (COGS score= 0.94; maximum PIP = 0.30; **Supplementary Fig. 7c**) and *MAP3K8* in MZL (COGS score = 0.90), prioritized through three variants interacting with its promoter at a suggestive locus ∼96 kb away: rs7080978 (PIP = 0.32), rs12570124 (PIP = 0.30) and rs4749562 (PIP = 0.14) (**Fig. 5d**).

Lower statistical confidence did not diminish the biological relevance of these variants. Among the 76 B-ALL risk variants tested by DLRA, 65 had low-to-moderate PIP, of which 68% received functional validation (**Fig. 3a, e**). Furthermore, genes supported by medium-PIP variants were as likely to be cancer-associated as those from high-confidence variants (**Fig 5e**) and tended to converge on the same BCM pathways. For instance, in MM, a pathway involving *PTEN* transcription included prioritized genes supported by strong signals (*CBX6* and *PHC3*), a suggestive high-PIP locus (*RRAGA*), and lower statistical confidence signals (*RCOR1* and *GATAD2A*; **Fig. 4i**; **Supplementary Fig 7d**).

Finally, by aggregating evidence across variants, epiCOGS also captured allelic heterogeneity^11,41,42^, as 12.5% of genes prioritized via moderate-confidence variants were supported by LD-independent signals. This is exemplified by *ETS1* locus in FL, which was prioritized by two credible sets localized in germinal center B-cell enhancers in independent LD blocks (**Fig. 5f**).

### 3D Chromatin Data Expand the Identification of Target Genes for BCM Candidate Causal Variants

Unlike conventional approaches that assign variants to genes based on linear proximity, epiCOGS leverages chromatin interaction evidence to expand the set of candidate target genes. Accordingly, only 18% of gene-disease associations could be established using exclusively coding or promoter variants, while the remaining 82% required variants located in promoter-interacting regions, which encompassed 65% of all variants (PIP > 0.05) contributing to gene prioritization (**Fig. 5g**; **Supplementary Fig. 7e**). Consistent with this, variants were located a median of 187 kb away from their prioritized target genes (**Fig. 5h**) and skipped an average of four intervening genes (**Supplementary Fig. 7f**).

By comparing epiCOGS gene assignments with the commonly used nearest transcription start site (TSS) approach, we found that the prioritized gene matched exclusively the nearest-TSS gene for only 24.1% of variants, while 36.5% were linked to both the nearest-TSS gene and at least one additional prioritized target (**Fig. 5i**). The remaining 39.4% of variants mapped to prioritized genes other than the nearest-TSS gene and would therefore have been missed by a proximity-based approach. We also examined whether variants located within introns were preferentially assigned to their host genes, as commonly assumed. Overall, 43.2% of variants were located within introns (**Fig. 5j**); however, only 32.4% of variants were linked exclusively to their host gene, while 35.7% were linked to both the host gene and other genes, and 31.8% exclusively to other genes. Together, these observations highlight the limitations of commonly used approaches based solely on genomic proximity in capturing potential regulatory variant–gene relationships.

### Genetic susceptibility can act before the presumed NCC

The NCC represents the healthy cellular context whose molecular and regulatory features most closely resemble those of the malignant cells and, in most cases, corresponds to the cell of origin where transformation is thought to initiate. However, inherited variants are present throughout development and may influence regulatory programs at earlier stages, preceding the onset of malignant transformation. Consistent with this hypothesis, restricting epiCOGS to the presumed NCC recovered 56% of gene-disease associations, while including the presumed NCC and its preceding cell types recovered an additional 31%. The remaining 13% of associations could only be recovered considering the full B-cell differentiation trajectory (**Fig. 5k**). Although these proportions may partly reflect limitations in chromatin interaction detection and NCC profiling, these suggest that inherited susceptibility may act through regulatory programs active at developmental stages preceding the presumed NCC, which could be reactivated during malignant transformation.

In some cases, the prioritized cell population, the predicted NCC, and the presumed cell of origin exhibited distinct regulatory landscapes. For example, *MYC*, a major oncogenic driver in MM, was prioritized in this BCM due to a genome-wide significant variant, rs1948915 (PIP = 0.99), that overlapped an active enhancer interacting with the *MYC* promoter in naïve B-cells, a developmental stage preceding the presumed cell of origin (post-germinal-center B lymphocytes) and the NCC (plasma cells; **Fig. 5l**). However, in plasma cells, the region lost H3K27ac, became primed, and showed no detectable promoter interaction, accompanied also by lower *MYC* expression (**Supplementary Fig. 7g**). Another case illustrating this pattern is *MYB*, a key B-cell TF prioritized in MM (COGS score = 0.93) due to its interaction with a risk variant overlapping an enhancer active and promoter-interacting in early B-cell stages, but becoming repressed in later populations, including plasma cells, where *MYB* expression declined (**Supplementary Fig. 7h-i**).

### BCM converge on shared genes and gene pathways through LD-independent variants

Epidemiologic studies, familial aggregation, and GWAS analyses suggest that different BCM share components of inherited susceptibility^43–46^. Such analyses primarily capture variant-level pleiotropy, whereby the same variants, or variants in LD, contribute to different BCM, but they overlook a potential layer of shared predisposition operating at the gene level.

Across the BCM analyzed, we identified 128 genes prioritized in at least two BCM, including 93 protein-coding genes (**Fig. 6a**). Several of these genes have well-established roles in cancer biology, such as *MYC* and the neighboring lncRNAs *CASC1*1 and *PVT1*, that were prioritized across six distinct BCM; or *MTAP*, *CDKN2A*, and *CDKN2B*, that were prioritized in three malignancies, including MM, B-ALL, and CLL.

**Fig. 6:**
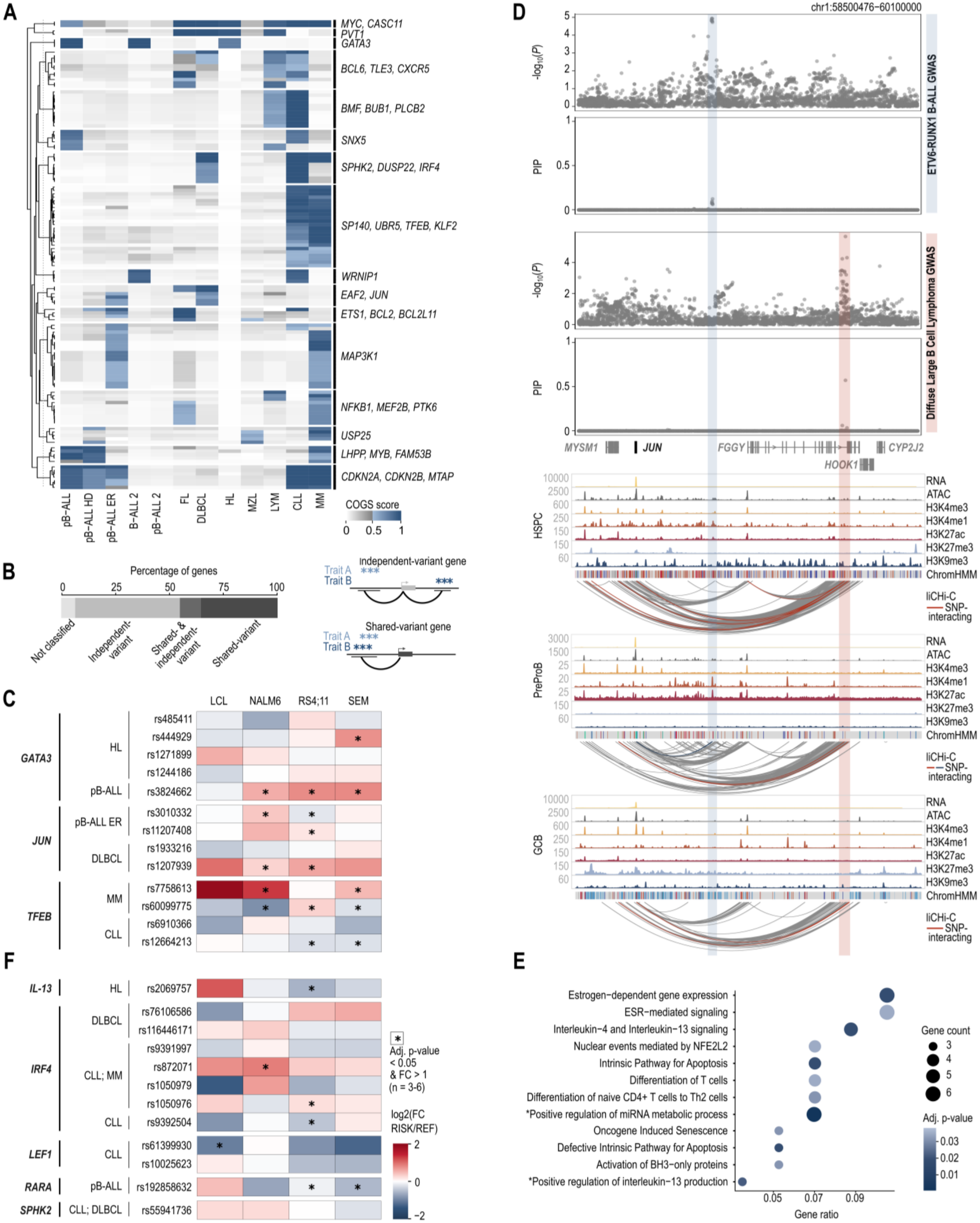
LD-Independent Variants Converge on Shared Genes and Pathways. **(A)** Heatmap of COGS scores for the 128 genes prioritized in at least two BCMs (BCM-shared genes). Blue indicates COGS scores above the prioritization threshold (COGS > 0.5), whereas grey indicates scores below the threshold. Selected relevant genes are annotated within each cluster. **(B)** Distribution of BCM-shared genes according to whether their prioritization is driven by LD-independent variants or by variants shared across malignancies (i.e., not LD-independent) (**left**). Schematic representation illustrating gene prioritization through shared or independent variants (**right**). **(C)** Heatmap showing DLRA results for three genes (*JUN, GATA3, TFEB*) shared between different BCM. Color indicates the change in normalized luciferase activity between RISK and REF alleles in log2 scale. The right column shows the corresponding independent set of variants and the corresponding BCM GWAS. Squares indicate significant differences (Benjamini-Hochberg-adjusted p-value ≤ 0.05, two-tailed t-test with unequal variances) and enhancer activity above the empty-vector control in at least one of the alleles. n = 6 for LCL and NALM6 and n = 3 for RS4;11 and SEM. **(D)** Regional association and PIP plots for the *JUN* locus in pB-ALL ER (blue) and DLBCL (red) GWAS datasets. Regulatory landscapes in hematopoietic stem and progenitor cells, prepro B-cells and germinal center B-cells are displayed according to RNA, open chromatin, histone modifications, ChromHMM states (see **Supplementary** Fig. 1c for legend) and liCHi-C data. liCHi-C interactions involving the prioritized variants are shown in red for DLBCL and in blue for pB-ALL ER. **(E)** Enrichment analysis of BCM-shared genes using Reactome and Gene Ontology (GO) databases. Redundant GO terms were removed based on semantic similarity (cutoff = 0.5). Terms marked with an asterisk correspond to GO terms. Dot color indicates the FDR-adjusted p-value, and dot size represents the number of genes contributing to each enriched term. **(F)** Heatmap showing DLRA results for five genes (*IL13*, *IRF4*, *LEF1*, *RARA*, *SPHK2*) in the IL-13 pathway. For technical details see Fig. 6C.

Interestingly, shared gene prioritization did not necessarily arise from the same underlying genetic variants or variants in LD. In fact, 48% of shared genes across BCM were prioritized through LD-independent variants (**Fig. 6b**; **Supplementary Data 9**), indicating that distinct signals converge on common targets. Notably, only 20 of these genes (32%) were prioritized in the same cell types across B-cell differentiation, whereas the rest showed cell type specific prioritization (**Supplementary Fig. 7j**). A selection of these LD-independent risk variants prioritized in different BCM targeting the same gene were functionally validated by DLRA (**Fig. 6c**), including those targeting the proto-oncogene *JUN*, that was prioritized in DLBCL and *ETV6-RUNX1* B-ALL through LD-independent variants interacting with its promoter in germinal center B-cells and precursor B-cells, respectively (**Fig. 6c, d**).

These BCM-shared genes converged on common biological processes more frequently than candidate genes prioritized in only one BCM (p-value = 0.014; **Supplementary Fig. 7k**), including apoptosis, transcriptional regulation and immune signaling (**Fig. 6e**). Among these, interleukin-13 (IL-13) production emerged as a potentially relevant process warranting further investigation to assess its clinical implications. Supporting its involvement, DLRA assays confirmed the functional activity of risk variants associated with pathway-related genes, including *IRF4*, *LEF1*, *RARA*, *SPHK2* and *IL13* (**Fig. 6f**). Together, these findings reveal common molecular mechanisms underlying susceptibility across BCM that extends beyond variant-level pleiotropy, with distinct, LD-independent genetic signals converging on shared genes and biological pathways.

### A shared distal regulatory landscape uncovers *ETS2*, *PSMG1* and *HMGN1* as new candidate genes for pediatric B-ALL susceptibility

B-ALL is the most common childhood leukemia, yet its inherited susceptibility remains understudied due to limited characterization of its NCC regulatory landscape. To address this gap, we integrated our B-cell regulatory roadmap covering progenitors and precursors B-cells, the putative NCC of B-ALL, with five B-ALL GWAS, including two pediatric subtype-specific GWAS (*ETV6-RUNX1* and hyperdiploid), and one study combining pediatric, adolescent and adult cohorts **(Supplementary Fig. 1b)**. Across these datasets, epiCOGS identified 191 protein-coding candidate susceptibility genes (COGS score > 0.5; **Supplementary Fig. 8a-e**; **Supplementary Data 5**), including the tumor suppressor *GADD45A* and the proto-oncogene *MYB*, the last one specifically prioritized in pediatric hyperdiploid B-ALL (**Supplementary Fig. 9a-i**).

The *ERG* locus illustrates the value of epiCOGS along with epigenetic data to discover candidate susceptibility genes. The locus has been previously associated with B-ALL susceptibility through rs9976326 (PIP = 0.98)^15, 47^. Both standard and functional fine-mapping identified a second credible set led by rs9979478 (PIP = 0.99)^15^, while functional fine-mapping also identified a third set of 18 variants in a suggestive signal approximately 50 kb away (**Fig. 7a**). All three credible sets mapped to *ERG* introns, but epiCOGS associated these with three distal targets 300-850 kb away: *ETS2*, *PSMG1*, and *HMGN1*, all strongly prioritized in early B-cells (presumed NCC) and not in late B-cell populations (**Fig. 7b**). Consistent with this pattern, variant-overlapping regions displayed active enhancer features and detectable interactions with the promoters of all three target genes in precursor B-cells, where these genes were highly expressed. Similar regulatory and expression patterns were observed in B-ALL cell lines. By contrast, at later stages of B-cell differentiation, these regions became quiescent or repressed, chromatin interactions were no longer detected, and target-gene expression declined (**Fig. 7b**).

**Fig. 7:**
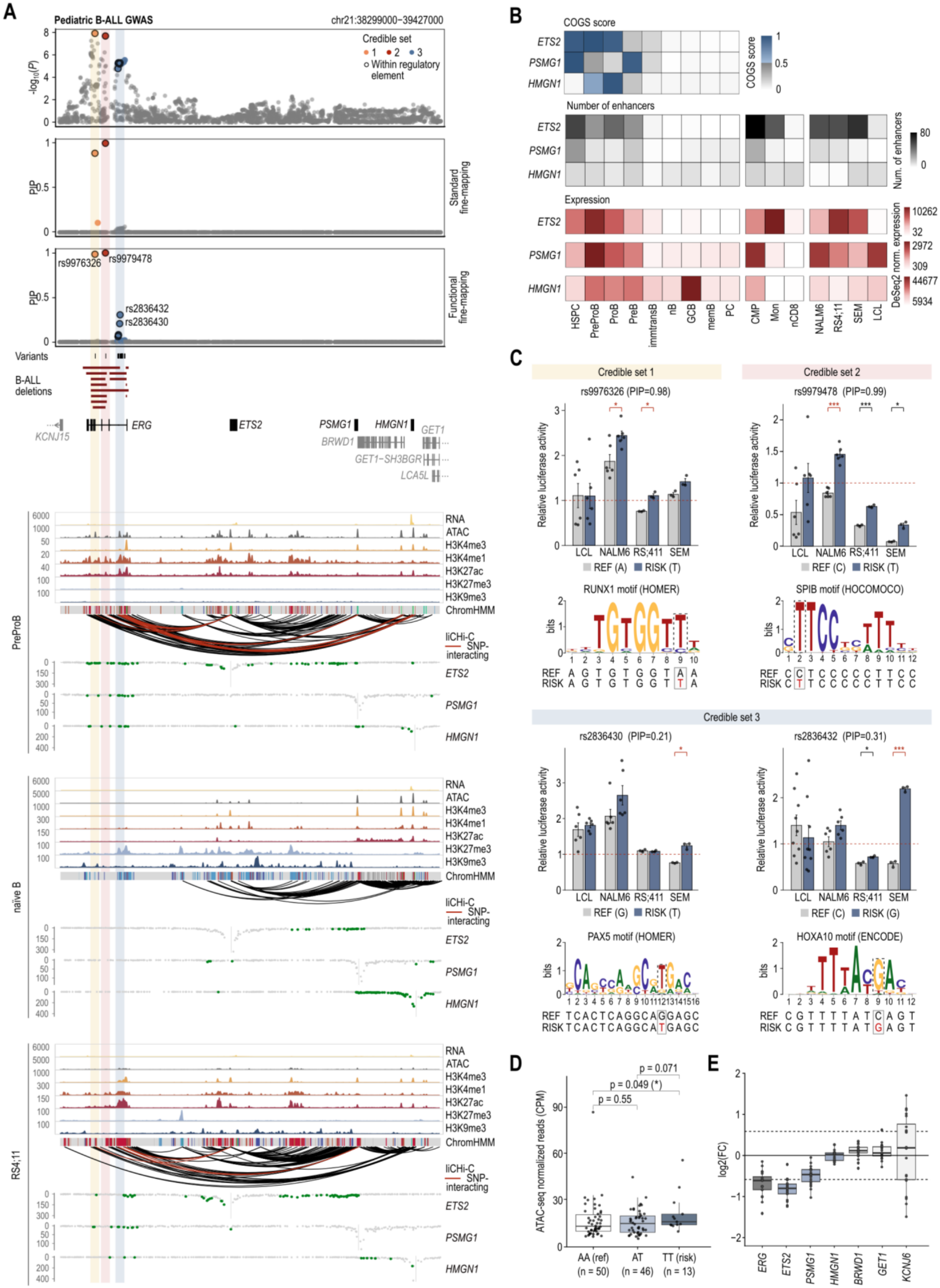
Beyond *ERG*: 3D epigenomics reveals distal target genes of pediatric B-ALL candidate causal risk variants. **(A)** Candidate variants and target genes of the *ERG* locus in the pB-ALL GWAS dataset. From top to bottom, plots show regional association plots, PIPs from standard and from functional fine-mapping. Variants are colored according to the credible sets identified by functional fine-mapping, with black outlines indicating overlap with a regulatory element. Tracks below represent the position of the prioritized variants and the somatic deletions regions detected in B-ALL patients. The lower tracks show the regulatory landscape of proB and naïve B cells, as well as of the B-ALL cell lines RS4;11 and SEM, according to RNA, open chromatin, histone modifications, ChromHMM states and liCHi-C data. Tracks below display CHiCAGO interaction outputs for each candidate gene. **(B)** Prioritization of candidate genes *ETS2*, *PSMG1* and *HMGN1*. The upper heatmap shows COGS scores across individual cell types along the B-cell differentiation trajectory. The middle heatmap shows the number of active enhancers interacting with each candidate gene along B-cell differentiation (**left**), non-B immune control cell types (**middle**) and model cell lines (**right**). The bottom heatmap shows mean gene expression levels (DESeq2-normalized counts). **(C)** Functional characterization of fine-mapped variants across the three credible sets, including DLRA assays (upper plots) and TF-binding motif analyses (bottom plots). The top variants from each credible set (PIP > 0.2) are shown. Nano-luciferase activity was normalized to Firefly-luciferase activity and to the empty-vector control to account for plate-to-plate variability. Asterisks indicate significant differences between REF and RISK alleles (Benjamini-Hochberg-adjusted p-value ≤ 0.05, two-tailed t-test with unequal variances). Only variant pairs showing a significant difference between REF and RISK alleles, with at least one allele exhibiting activity above the empty-vector control, were considered functionally active and are highlighted in red. Motif analyses show selected disrupted TF-binding motifs, with genomic sequences below and risk alleles highlighted in red. **(D)** ATAC-seq coverage at rs9976326 in 156 B-ALL patients^34^, stratified by genotype. Normalized read counts are expressed as counts per million (CPM). Genotypes were inferred from ATAC-seq reads based on read coverage of the reference and risk alleles (see **Methods**). P-values were calculated using one-tailed Wilcoxon rank-sum test. **(G)** Log2 fold changes in expression of selected genes between B-ALL samples with deletions affecting *ERG*-linked active enhancers and those without such deletions in the St. Jude B-ALL cohort. Genes include *ERG* (dark grey); the epiCOGS candidate genes *ETS2*, *PSMG1* and *HMGN1* (blue); and non-prioritized genes (light grey), including *BRWD1*, which interacts with deleted regions in prepro B-cells), and the nearest but not interacting genes *GET1* and *KCNJ6*.

Motif disruption analysis predicted that rs9976326 and rs9979478 create RUNX1 and SPIB binding motifs, respectively, key B-cell TF (**Fig. 7c**). The top variants in the newly identified set, rs2836430 and rs2836432 (PIP = 0.21 and 0.31), were predicted to create motifs for additional B-cell relevant TF, including PAX5 and HOXA10. DLRA confirmed regulatory effects for these four variants (**Fig. 7c**), where risk alleles increased enhancer activity, consistent with predicted gains in TF binding.

In primary B-ALL samples^34^, the enhancer harboring the risk variant rs9976326, the only variant with sufficient genotype information for allele-specific analysis, showed greater accessibility than the non-risk allele (**Fig. 7d**). Although not definitive, these findings complement the in vitro evidence for allele-specific regulation in primary leukemia.

Finally, somatic alterations provided additional evidence. The genomic region overlapping these three credible sets is deleted in approximately 3–7% of B-ALL cases, particularly those with DUX4 rearrangements. As we previously showed^23^, these deletions were associated with more than a 1.5-fold reduction in *ETS2* and *PSMG1* expression, providing functional evidence for their roles as novel B-ALL susceptibility genes (**Fig. 7e**). In contrast, no comparable reductions were observed in nearby genes not prioritized by epiCOGS, such as *BRWD1* and *GET1*, or in *HMGN1*, despite its previously reported overexpression in B-ALL^48^, potentially reflecting compensatory regulatory mechanisms. Overall, these observations provide evidence that regulatory elements harboring intronic *ERG* risk variants may contribute to the regulation of prioritized distal target genes, particularly *ETS2* and *PSMG1,* and potentially *HMGN1* as well.

## Discussion

GWAS have successfully identified predisposition loci for many complex diseases; however, the causal variants, target genes and mechanisms underlying these associations often remain unclear. To address this gap, we developed epiCOGS, a framework that integrates multivariate functional fine-mapping with gene-level evidence aggregation to improve the identification of candidate causal variants and their target genes. By aggregating evidence across multiple variants linked to each gene, epiCOGS avoids indiscriminate prioritization of genes contacted by candidate variants while enabling gene prioritization even in the absence of high-confidence causal variants, a common challenge in moderately powered GWAS and loci characterized by extensive LD and complex regulatory landscapes. Importantly, this framework should be best viewed as a framework for generating biologically informed hypotheses from GWAS, rather than as a definitive catalogue of risk variants and causal genes. More broadly, epiCOGS is scalable to different diseases, as it requires only GWAS summary statistics together with functional annotations and chromatin interaction data from one or more disease-relevant cell types, without relying on heuristic decisions.

Despite extensive investigation, the genetic architecture of BCM susceptibility remains incompletely characterized, partly due to limited understanding of the gene-regulatory landscapes of their NCC. As a first step towards addressing this gap, we leveraged our recently developed regulatory roadmap of human B-cell differentiation, which covers most BCM NCC, and integrated it with GWAS datasets for seven BCM using epiCOGS. The incorporation of epigenetic and chromatin interaction data improved variant prioritization and identification of target genes, even at medium or low statistical confidence signals that conventional analyses may be missed. Our results showed the relevance of incorporating chromatin interaction data, as variant-to-gene assignment methods based solely on genomic linear proximity may overlook many potential regulatory links.

We identified enhancers active in the NCC as major carriers of inherited risk, with their contribution strongly shaped by cellular lineage and developmental stage. Cell-type-specific analyses further suggested that BCM susceptibility may extend beyond transcriptional deregulation in the presumed NCC, as one-third of candidate genes were identified in earlier cell populations, including stages preceding the presumed onset of malignant transformation. The prioritization of major oncogenic drivers, such as *MYC* and *MYB*, lends support to this hypothesis. However, these findings should be interpreted cautiously and warrant further investigation, as this pattern may partly reflect limitations in promoter-interaction map coverage, the absence of rare B-cell populations from the roadmap, and cellular heterogeneity inherent to bulk profiling. Moreover, associations identified at earlier developmental stages could not reflect the true causal genes underlying disease susceptibility. Nevertheless, the presence of variant-gene interactions in these preceding cell populations points to transient developmental vulnerabilities along B-cell differentiation or regulatory programs that could be reactivated during malignant transformation. Analyses of premalignant states and malignant cells will be needed to distinguish these possibilities.

Furthermore, we observed convergence at the gene level across BCM, extending beyond previously reported variant-level pleiotropy ^43–46^. In total, 128 genes were prioritized in more than one BCM, and nearly half of them were supported by LD-independent variants. Thus, distinct inherited loci may converge on shared susceptibility genes and pathways, adding a further layer of complexity to BCM susceptibility while providing a basis for investigating common pathogenic mechanisms and potential pan-BCM therapeutic vulnerabilities, including the IL-13 signaling pathway. In addition, the involvement of IL-13 gene pathway raises the possibility that germline risk variants influence BCM susceptibility by modulating crosstalk between malignant B-cells and their microenvironment, rather than acting solely through cancer cell-intrinsic mechanisms. This hypothesis warrants further investigation.

At a finer resolution, we also found allelic heterogeneity^11,41,42^ where multiple medium and low statistical confidence genetic signals can converge on individual target genes, even when arising from independent LD blocks. Together, these findings suggest that BCM susceptibility reflects not only shared genetic targets across malignancies but also the cumulative contribution of several regulatory variants acting on individual genes.

Despite the findings outlined above, several limitations should be considered when interpreting these results, primarily intrinsic to the data used. In addition to the limitations of the B-cell differentiation roadmap discussed above, our study is subject to limitations inherent to the GWAS datasets. Although epiCOGS can extract biologically informed signals from associations below genome-wide significance, the most underpowered datasets yielded more limited results. Furthermore, all GWAS cohorts comprised individuals of European ancestry, limiting the generalizability of our findings to other populations. In addition, our analyses do not account for potential effects of risk variants in non-B-cell populations, including components of the tumor microenvironment that can contribute to BCM pathogenesis, particularly in lymphomas. Nevertheless, the biological relevance of prioritized variants and genes is supported by multiple lines of evidence. Prioritized variants were predicted to disrupt binding motifs of key B-cell TF, like PAX5, RUNX1 or PRDM1. At the gene level, prioritized genes showed higher expression than neighboring non-prioritized genes in healthy B-cells and BCM, were more frequently annotated as potential cancer-associated genes by three external sources and were more often essential in hematologic cancer.

In addition, the biological relevance of our findings was also supported by DLRA, as well as with analyses of somatic deletions of enhancers harboring prioritized variants. In reporter assays, despite these do not recapitulate the endogenous chromatin context of primary cells, 72% of the B-ALL association signals showed allele-specific enhancer activity. Moreover, somatic *ERG* deletions overlapping the credible sets were associated with more than a 1.5-fold reduction in expression of the predicted target genes *ETS2* and *PSMG1* in primary samples, providing independent functional support for these candidates. ETS2 is a RAS/MAPK-responsive TF with context-dependent oncogenic or tumor-suppressive roles^49–51^, while PSMG1 acts as a chaperone for 20S proteasome assembly^52,53^. Although our deletion experiments did not validate *HMGN1*, possibly owing to compensatory mechanisms, the small protein it encodes binds nucleosomes and loosens chromatin by competing with histone H1^54^, thereby lowering H3K27me3^55^; given that its increased dosage drives B-ALL in trisomy 21^56^, a contribution to B-ALL susceptibility remains plausible. Finally, allele-specific analysis of B-ALL ATAC-seq data suggested association between risk variant rs9976326 and gain of local chromatin accessibility, consistent with a gain-of-function effect detected by dual-luciferase reporter assays. Extending these analyses to the remaining prioritized variants and genes will be important to determine which candidates have direct causal roles in disease susceptibility.

In conclusion, our study establishes epiCOGS as a scalable framework for integrating GWAS with cell-type-specific gene regulatory annotations and chromatin interactions to refine the prioritization of susceptibility variants and their target genes. Its application in the BCM context provides a resource for further investigating the genetic and regulatory mechanisms underlying BCM risk and for guiding future functional and translational studies.

## Methods

### GWAS summary statistics

Summary statistics of European-ancestry GWAS datasets for BCM were obtained from the studies listed in **Supplementary Data 10**). Summary statistics for the Lymphoma UKBB data set were obtained from the UK Biobank - Neale Lab (UK Biobank, n.d.; http://www.nealelab.is/uk-biobank) under the accession ID C_LYMPHOMA. ^49^ Summary statistics for IMD and non-immune traits used as controls were downloaded from the GWAS Catalog NHGRI-EBI (**Supplementary Data 10**).

All analyses of this study have been conducted in GRCh38 genome assembly, except for variant enrichment analysis in functional annotations using GREGOR, which requires GRCh37 coordinates. Accordingly, genomic coordinates were converted to the appropriate genome assembly using LiftOver^57^ when necessary.

### Variant enrichment in functional annotations

Enrichment of trait-associated variants in functional annotations was conducted using GREGOR (Genomic regulatory elements and GWAS overlap algorithm; 1.4.0)^26^. For each GWAS dataset, suggestive variants (p-value < 10^-6^) were first extracted from the summary statistics and clumped to obtain a set of approximately independent index variants. Clumping was carried out using PLINK^58^ (1.9) using the European reference panel from the 1000 Genomes Project (GRCh37, release 20130502_v5b) with the following arguments: --clump-p1 10e-6 --clump-p2 0.05 and --clump-r2 0.2.

The following functional annotations were evaluated for the *in vivo* gene-regulatory roadmap of human B-cell differentiation^23^: active promoters, active, primed and poised enhancers, heterochromatin regions, H3K27ac peaks, and ATAC-seq peaks. Annotations for four non-immune control cell types were obtained from the NIH Roadmap Epigenomics Project (**Supplementary Data 10**). The downloaded datasets included the expanded 18-state ChromHMM segmentation, H3K27ac peaks, and DNase I hypersensitive sites, which were used as a proxy for open chromatin. ChromHMM states from the Roadmap Epigenomics Project were matched to those defined in this study based on their emission probability matrices as specified in **Supplementary Data 10**.

GREGOR analyses were performed using an LD threshold of r² = 0.7, an LD window size of 1 Mb, MIN_NEIGHBOR_NUM = 500, and the 1000 Genomes European population as the reference panel. As enrichment value, we computed the ratio between the observed number of index variants within a given annotation and the corresponding expected number (InBed_Index_variant / ExpectNum_of_InBed_variant). Statistical significance was assessed using the p-values reported by GREGOR and adjusted for multiple testing with Bonferroni correction applied separately for each genomic annotation.

Lineage-specific annotations were defined on a mutually exclusive basis as regions present in at least one lymphoid cell population and absent from all myeloid cell populations (lymphoid-specific), or vice versa (myeloid-specific). Maturation state-specific annotations were similarly defined as regions present in at least one late-stage immune cell population and absent from all early-stage populations (late-specific), or vice versa (early-specific).

### EpiCOGS framework

EpiCOGS is an integrative computational framework that combines GWAS summary statistics with epigenetic and chromatin conformation data in order to improve the interpretation of non-coding genetic associations, by integrating well-established computational methods in a single framework.

#### Estimate prior causal probabilities with PolyFun

First step focuses on variant prioritization through functionally informed multivariate fine-mapping, by using PolyFun^31^ (https://github.com/omerwe/polyfun commit 8b17b4e) to estimate prior causal probabilities and susieR, to conduct the fine-mapping. Prior causal probabilities were estimated following the PolyFun workflow for custom functional annotations. As reference panel we used the Phase 3 release of the 1000 Genomes Project mapped to the GRCh38 (20190312 release). Regulatory elements were intersected with variants from the reference panel, and LD scores were computed using the compute_ldscores.py script from PolyFun using a window size of 1 Mb (--ld-wind-kb 1000). LD score weights were generated using the same script without supplying functional annotations.

GWAS summary statistics were subsequently harmonized with the reference panel by retaining only variants present in both datasets. Allele harmonization was performed using the *snp_match* function from the bigsnpr R package (1.12.21)^59^. Variants were matched using positional identifiers, and allele swaps were corrected by reversing the direction of the association effect (multiplying the z-score by −1). Variants requiring strand flipping were excluded. The harmonized summary statistics were then processed using the PolyFun munging script, retaining variants with MAF ≥ 0.01. Quality control metrics of summary statistics harmonization assessed by epiCOGS are provided in **Supplementary Data 11**.

For each BCM, the following annotations were included: coding regions (CDS regions defined in Ensembl release 104), liCHi-C promoter-interacting regions from the candidate NCC; active promoters and enhancers (active, primed and poised) overlapping open chromatin in the candidate NCC; non-NCC B-cells active enhancers, defined as open active enhancers from non-NCC B-cell populations that did not overlap enhancer regions in the NCC (using setdiff function from GenomicRanges (1.62.1)^60^ R package). For those BCMs with more than one defined NCC (e.g. B-ALL), we included annotation tracks for each cell population separately. PolyFun was run using the selected functional annotations together with the Base annotation, to estimate per-variant prior causal probabilities.

#### Functionally informed fine-mapping with susieR

To ensure compatibility with multiCOGS framework, fine-mapping was performed at the level of approximately independent LD blocks. For this, harmonized GWAS summary statistics were intersected with the predefined LD blocks (downloaded from https://github.com/jmacdon/LDblocks_GRCh38), and only blocks containing at least one variant with P < 5×10□□ were retained for fine-mapping. LD blocks overlapping the major histocompatibility complex (MHC; GRCh38: chr6:28,510,120-33,480,577) were excluded because of their highly complex LD structure.

For each selected LD block, LD matrices were computed for the reference panel using PLINK with arguments --r square and --keep-allele-order, generating pairwise Pearson’s correlation coefficients for all variants within each LD block.

Fine-mapping was performed independently for each LD block using the *susie_rss* function from susieR (0.14.2)^61,62^ R package. All analyses were performed using a credible set coverage of 0.90 and a maximum of 100 iterations (max_iter = 100). Two fine-mapping models were generated: (i) assuming a single causal variant (L = 1) and (ii) allowing up to five causal variants (L = 5). For each model, fine-mapping was performed both without functional priors (standard fine-mapping) and with PolyFun-derived prior causal probabilities (functionally informed fine-mapping).

As inconsistencies between summary statistics and the reference panel can generate misleading fine-mapping results, epiCOGS incorporates several diagnostic metrics to assess the reliability of each fine-mapped LD block based on three main aspects: (i) consistency between GWAS summary statistics and the LD reference panel, (ii) convergence of the fine-mapping model, and (iii) the strength of the association signals captured within the resulting credible sets (**Supplementary Data 11**).

Consistency between summary statistics and LD information was evaluated using the λ (lambda) regularization parameter, a scalar regularization weight between 0 and 1 that gives information about the consistency between the summary statistics z-scores and LD matrix, estimated using the *estimate_s_rss* function from susieR. Additionally, visual exploration of diagnostic plots with *kriging_rss* function was performed. LD blocks exhibiting substantial inconsistencies (λ > 0.4) are flagged for exclusion from downstream interpretation. Convergence of the Iterative Bayesian Stepwise Selection (IBSS) algorithm after 100 iterations was evaluated, as failure to converge may indicate complex LD patterns, insufficient statistical resolution or incompatibilities between the summary statistics and the reference panel. Non-convergent LD blocks were flagged as lower-confidence results. Finally, the composition of credible sets was evaluated to determine whether they capture variants showing evidence of genetic association. LD blocks in which credible sets do not include variants with at least suggestive evidence level (at least one variant with p-value < 5×10^-5^) were flagged as low-confidence results.

The genome-wide fine-mapping that were ultimately used as input for multiCOGS were generated by integrating the fine-mapping outputs with the quality control assessments, based on a set of decision of decision rules in order to select the most statistically reliable output for each LD block. The preferred source of PIP corresponds to the SuSiE fine-mapping analysis performed under the multiple-causal-variant model (L=5). Results from this model are retained whenever the corresponding LD block passes all quality-control criteria. Alternative strategies are adopted for loci that do not meet the predefined quality criteria: in particular, LD blocks exhibiting evidence of LD inconsistencies, model non-convergence, or suboptimal fine-mapping performance are reassigned to more conservative fine-mapping models.

For LD blocks in which the multiple-causal-variant model produced unstable results or failed quality-control criteria, posterior probabilities from the single-causal-variant model were retained. This approach was considered more robust because it reduces the dependence on accurate LD estimation, an important consideration when using external reference panels. Similarly, when the multiple-causal-variant model identified only a single credible set and the corresponding single-causal-variant analysis produced a stable solution, the latter was preferentially selected.

For LD blocks that could not be reliably fine-mapped using SuSiE, PIP derived from approximate Wakefield’s Approximate Bayes Factor (ABF) fine-mapping, computed using the finemap.abf function from the coloc R package (5.2.3)^63–65^. Although ABF does not model multiple causal variants and cannot incorporate functional prior, it provides a suitable alternative to ensure complete genome-wide coverage required for downstream gene-prioritization analyses. Likewise, ABF fine-mapping was also used for LD blocks that were not selected for SuSiE analysis because they lacked evidence of association.

#### MultiCOGS

Following fine-mapping, candidate genes were prioritized using the multiCOGS algorithm^30^, which assigns each gene a COGS score ranging from 0 to 1 by integrating the PIP of variants across three mutually exclusive functional categories: (i) coding variants; (ii) promoter variants, defined as variants located in the promoter restriction fragment captured or its immediately adjacent fragments; and (iii) promoter-interacting variants, if they map to distal restriction fragments interacting with the gene promoter, as determined by liCHi-C data. Specifically, the dfb35e7 commit of multiCOGS software was used (https://github.com/FunctionalGeneControl/multiCOGS).

Coding variants were annotated using the Ensembl Variant Effect Predictor (VEP, 112)^66^. For annotating liCHi-C interactions, TSSs were defined using the Ensembl GRCh38 release 104 gene annotation. TSSs from transcripts belonging to the following biotypes were included: protein_coding, processed_transcript, miRNA, lncRNA, TR_V_gene, TR_D_gene, TR_J_gene, TR_C_gene, IG_C_gene, IG_J_gene, IG_D_gene, and IG_V_gene. Furthermore, genes from the histone cluster were filtered out from the prioritization results due to being a region with high gene-density for which liCHi-C with HindIII restriction enzyme does not have enough resolution.

For each BCM dataset, multiCOGS was initially applied to the combined set of all B-cell populations liCHi-C data. Furthermore, to evaluate the contribution of coding and promoter components, multiCOGS was also run for each trait without providing liCHi-C data. Finally, to assess cell type-specificity, multiCOGS was applied separately to each B-cell population as well as to biologically relevant combinations of populations: the candidate NCC alone and the candidate NCC together with their preceding cell subtypes. Results of gene prioritization, including the contributions of individual COGS components and cell subtypes, are provided in **Supplementary Data 5**.

### Evaluation of functional fine-mapping

To evaluate functional fine-mapping performance against fine-mapping without functionally informed prior (standard fine-mapping), analyses were restricted to LD blocks with a minimum association p-value < 10^-6^ for which fine-mapping with SuSiE was successfully completed.

### Analysis of chromatin accessibility in B-ALL data

Raw ATAC-seq data from 156 B-ALL patients^34^ were obtained from the NCBI database under accession identifier PRJNA940132 and converted to fastq format using fasterq-dump from SRA toolkit (3.1.1). Data was processed as described in the multi-omics data processing section to obtain a set of ATAC-seq peaks for each patient.

### Motif disruption analysis

Motif disruption analysis was performed using MotifbreakR R package (2.24.0)^67^. We selected variants that were either included in a credible set and/or with PIP > 0.1. Variant information was obtained from dbSNP build 155 using SNPlocs.Hsapiens.dbSNP155.GRCh38 R package with the reference genome provided by BSgenome.Hsapiens.UCSC.hg38. MotifbreakR was used with the following parameters: filter by p-value (1e-4) and “ic” scoring method, with the TF motif databases: HOCOMOCO, HOMER, ENCODE-motif and JASPAR2024, restricted to human TF motifs. Only motif disruption classified as “strong” by the software were conserved.

To prioritize TF disrupted by fine-mapped variants, a TF-specific score was calculated for each GWAS dataset. For each TF, the summed posterior inclusion probability (sPIP) was calculated by summing the PIP values of all variants predicted to strongly disrupt a motif for that TF, i.e. *sPIP_t_*(*TF*) = ∑*_i_ PIP_it_* for variants *i* that overlap the TF and trait *t*. To account for the baseline probability that TF motifs may be disrupted by chance, we normalized this measure using a background model. For each trait, we generated a set of control variants by randomly sampling variants from the same LD blocks as the prioritized variants and matching them by allele frequency, with three control variants selected per fine-mapped variant. Motif disruption analysis was then performed on these control variants using the same motifbreakR parameters. With this background set, we estimated the expected frequency with each TF motif is disrupted, *π*(*TF*). The expected summed posterior probability for each TF was calculated by multiplying *π*(*TF*) by the total posterior probability from fine-mapping for a given trait, *E*[*sPIP_t_*(*TF*)] = *π*(*TF*) ∑*_i_ PIP_it_* where the sum is taken over all finemapped variants, not just those overlapping a TF. Finally, we computed a normalized TF score as the ratio between the observed sPIP and the expected sPIP, adding 0.001 to numerator and denominator to avoid division by zero: 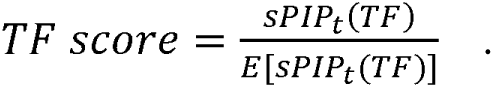

Cell type-specific TF marker sets were obtained from the manually curated TF-Marker database^68^, by selecting TF annotated as *TF*, *markers* or *potential markers* for each cell type. Additionally, an extended, manually curated set of B-cell-associated TF was generated in-house based on previously published literature^23^.

TF were subsequently classified into hierarchical, mutually exclusive categories according to their cell type annotations. First, TF included in either the in-house B-cell TF list or the B-cell-associated set from the TF-Marker database were classified as B-cell TF. TF annotated as T-cell or progenitor cell markers in the TF-Marker database were classified accordingly as T-cell TF or progenitor cell TF, respectively. TF not assigned to any of the preceding categories but annotated for other cell types were classified as other TF, encompassing adipocytes, bone, liver, epithelial, muscle, mesenchymal, endothelial, pancreatic, osteoblast, melanocyte, fibroblast, nerve, smooth muscle and glial cells. Statistical comparisons of B-cell-associated TF and progenitor cell-associated TF against all other groups were performed using two-tailed Wilcoxon rank-sum tests.

### Promoter state analysis of candidate genes

Gene promoters were defined as the genomic region extending from 1,000 bp upstream to 200 bp downstream of the TSS, based on the GRCh38 gene annotation (GENCODE release 104). Only TSSs corresponding to protein-coding transcripts were considered. Promoters were classified as active if they overlapped ChromHMM states 1 or 5, characterized by the simultaneous presence of H3K4me3 and H3K27ac, and an ATAC-seq peak, in at least one cell type from the B-cell differentiation trajectory. For each BCM GWAS dataset, candidate genes were defined as genes with COGS score > 0.5 and were included in the analysis. For genome-wide results, all annotated protein-coding genes were considered.

### Transcriptomics analysis of candidate genes

To assess gene expression across B-cell differentiation, transcript-per-million (TPM) values were calculated for each gene in each cell population of the B-cell differentiation trajectory. For each cell type, mean TPM values were calculated across biological replicates. For each GWAS dataset, LD blocks containing at least one candidate gene were identified. Within these LD blocks, expression levels were compared between candidate genes (COGS score > 0.5) and non-candidate genes (COGS ≤ 0.5) to assess whether candidate genes showed higher expression across the B-cell differentiation trajectory. Differences in expression were assessed using a Wilcoxon test independently for each GWAS dataset.

To assess the specificity of candidate-gene expression to B-cells, transcriptomic data from 11 healthy non-immune tissues and primary CD3+ cells were obtained from the Epigenomics Roadmap project (**Supplementary Data 10**). Raw sequencing data were downloaded from the NCBI database and converted to FASTQ format using fasterq-dump from the SRA Toolkit (3.1.1). RNA-seq data were subsequently processed as described in multi-omics data processing section, and mean TPM values were calculated across biological replicates for each tissue or cell population.

RNA-seq datasets from BCM and other cancer types were obtained from multiple publicly available resources, including Genomic Data Commons (GDC)^69^ cohorts accessed through the UCSC Xena platform, the St. Jude Children’s Research Hospital repository^70^, and distinct GEO datasets (GSE66117, GSE167968 and GSE81089), as detailed in **Supplementary Data 10**. When available, TPM matrices were downloaded. For NSCLC and MM dataset feature counts were downloaded and processed to TPM. For the CLL dataset, FPKM values were downloaded and converted to TPM. For the B-ALL Sant Jude dataset, HTSeq counts were downloaded and converted to TPM.

To compare expression between candidate and non-candidate genes across tissues, we computed the fold change between the median log2 TPM values of candidate vs. non-candidate genes for each tissue.

### Gene-cancer associations using external resources

Gene-cancer associations were annotated using three complementary external data resources. Analyses included all protein coding genes located within prioritized LD blocks, defined as blocks containing at least one prioritized candidate gene.

First, cancer driver gene annotations were obtained from Cell Model Passport^38^ (version 20241212), which classifies cancer driver genes and their mechanism of action based on mutational evidence integrated from the intOGen and COSMIC Tier 1 gene sets.

Second, gene-cancer associations were assessed using the oncoEnrichR^39^ R package (1.6.0). Ensemble gene identifiers were used as the query type, with default parameters. To specifically evaluate associations with hematological malignancies, the *cancer_association_rank* function was run separately with *tumor_site* argument set to Lymphoid or Myeloid. Cancer associated genes were defined as those genes presenting an association to any cancer type and/or defined as driver genes, tumor suppressors or oncogenes.

Finally, evidence for the oncogenic potential of prioritized genes was assessed using OncoScore R package (1.36.0)^71^, a literature-based text-mining tool that assigns scores ranging from 0 to 100 according to the frequency of gene mentions in PubMed publications. OncoScore queries were performed for all protein coding genes within prioritized LD blocks on 12 May 2026. Genes with an OncoScore above the established threshold of 21.09 were considered to have literature-supported oncogenic potential.

Based on these annotations, candidate genes were classified hierarchically as high-, medium-, or low-confidence cancer genes. High-confidence genes included Cell Model Passport driver genes, oncoEnrichR-annotated blood cancer genes, and cancer-associated genes with OncoScore ≥ 50. Medium-confidence genes included genes associated with other cancer types by oncoEnrichR or with OncoScore ≥ 35 and < 50, while genes with OncoScore ≥ 21 and < 35 were classified as low confidence. Genes not meeting any of these criteria were labeled as not classified.Cancer-gene annotations are provided in **Supplementary Data 6**. Differences in the proportion of cancer-gene annotations in candidate and non-candidate genes were assessed using Fisher’s exact tests.

### Gene essentiality

Gene essentiality was assessed using CRISPR Dependency Fitness Scores from^40^ from the Cancer Dependency Map accessed through the Cell Model Passport (version 20250624). Specifically, we used the loss of fitness score, calculated as the scaled Bayesian factors values multiplied by -1, which quantifies the reduction in cell viability following gene inactivation via CRISPR/Cas9 screening. Scores < 0 indicate a statistically significant reduced cellular fitness following gene perturbation. Genes with a loss of fitness score <-1 were classified as highly essential.

The analysis was restricted to cell lines representing BCM. Specifically, a total of 47 cell lines with the following cancer type annotations were selected: B-Lymphoblastic Leukemia, Burkitt’s Lymphoma, Plasma Cell Myeloma, Hodgkin’s Lymphoma, B-cell Non-Hodgkin’s Lymphoma and Other Blood Cancers. Differences in the proportion of highly essential genes in candidate and non-candidate genes were assessed using Fisher’s exact tests.

### Gene Ontology and Pathways Enrichment Analysis

Gene Ontology (GO) and pathway enrichment analyses were performed for candidate genes (COGS score > 0.5) in each GWAS dataset. Enrichment analyses were conducted using the enrichR R package (3.4)^72^, using the set of genes captured by the PCHi-C capture system as the background gene universe. Four gene-set and pathway databases were assessed: KEGG^73^ (2026), GO Biological Process^74^ (2025), Reactome Pathways^75^ (2024), and MSigDB Hallmark^76^ (2020). For each GWAS dataset and enrichment database, multiple-testing correction was performed using false discovery rate (FDR), and terms with an FDR-adjusted p-value < 0.05 were considered significantly enriched. Enrichment analysis results are provided in the **Supplementary Data 7.**

To visualize enriched terms, pairwise Jaccard distances were calculated based on overlapping gene sets, followed by hierarchical clustering using the average-linkage method. The resulting dendrogram was partitioned into 11 clusters using the cutree function, and enrichment terms were displayed according to these clusters. Additionally, the 15 top-ranked Reactome Pathways enrichment terms were visualized using bar plots. Pathways were ranked according to the Combined Score reported by enrichR, which integrates the statistical strength of the enrichment with its statistical significance.

### Drug targeting analysis

Drug-gene associations for prioritized genes were obtained from the Open Targets Platform^77^ (26.03), using the Clinical Target data and gene names as identifiers. Drug development status was classified according to the maximum clinical stage reported for each target into early phase (IND, Phase 1, Phase 1/2, or Phase 2), late phase (Phase 2/3 or Phase 3), or approved.

Drug mechanisms of action were obtained from the Open Targets Drug-Mechanism of Action dataset and grouped into four broad categories: Activator (activator, agonist, partial agonist, or opener), Inhibitor (antagonist, antagonist/degrader, inhibitor, inhibitor/modulator, or blocker), Degrader, and Other (all remaining action types).

Drug-gene associations results are provided in **Supplementary Data 8**.

### Aggregation of medium and low statistical confidence signals

Gene-variant associations were extracted from epiCOGS results for coding, virtual promoter and promoter-interacting variants. For each trait, genes were classified according to the maximum PIP of their associated variants as high-confidence (PIP ≥ 0.5), medium-confidence (0.1 ≤ PIP < 0.5), or low-confidence (PIP < 0.1).

To assess whether candidate genes were supported by multiple independent association signals, associated variants (PIP > 0.05 and/or included in a credible set) were grouped according to their LD. Pairwise LD (r²) was calculated using the LDlinkR R package (1.4.0)^78^ and the CEU population from the 1000 Genomes Project. variants with r² > 0.2 were considered correlated and assigned to the same variant set. Overlapping LD groups were merged into a single variant set. Variants not belonging to any correlated group were considered individual variant sets.

### Evaluation of chromatin interactions relevance

To assess the contribution of chromatin interactions to gene prioritization, variants assigned to candidate genes by COGS were classified into mutually exclusive categories according to their COGS-defined annotation: coding variants; promoter variants, located within -1 kb to +200 bp of the gene TSS; virtual promoters, located in the captured fragment or the contiguous ones but outside this promoter region; and promoter-interacting regions.

To compare COGS-based gene assignment with a nearest-gene approach, variants linked to prioritized protein-coding genes were additionally assigned to the nearest TSS of protein-coding genes annotated in Ensembl release 104. Variants were also classified according to their genomic annotation using Ensembl release 104, following a hierarchical classification of promoter ≤1 kb, promoter 1-2 kb, promoter 2-3 kb, 5′ UTR, first exon, other exon, 3′ UTR, and intron.

### Assessment of gene prioritization contribution across B-cell trajectory

To determine the number of prioritized genes according to the B-cell populations included in the analysis, genes were first classified hierarchically based on the cell type set used to run epi-multiCOGS: genes prioritized using the NCC alone; genes not prioritized in the NCC alone but prioritized when additional preceding cell types were included; and genes requiring the full B-cell differentiation trajectory for prioritization. To assess cell type specificity, genes prioritized through promoter-interacting variants (i.e., genes with a COGS score < 0.5 for the virtual promoters and coding components) were further classified hierarchically according to their COGS scores in individual cell types. Genes were classified as NCC-specific if they were prioritized only in the NCC; NCC-shared if they were prioritized in the NCC and in one or more additional B-cell populations; preceding-to-NCC if they were prioritized in cell types preceding the NCC; other B-cells if they were prioritized in other individual B-cell populations; and aggregate B-cells if they were not prioritized in any individual cell type (COGS score< 0.5) but exceeded the prioritization threshold when all B-cell populations were considered jointly.

### BCM-shared susceptibility

BCM-shared genes were defined as genes prioritized in at least two traits. The five B-ALL GWAS datasets were considered a single trait. To classify BCM-shared genes according to whether their prioritization was driven by shared or LD-independent variants across traits, we used the same analytical approach as the one applied for evaluating LD-independence of variants within the same BCM described above. Genes were classified as shared-variant genes when the linked variants across traits belonged to the same LD-defined variants group, and as independent-variant genes when the linked variants belonged to distinct LD groups. Genes that could not be assigned to either category were because they lacked an association with variants with PIP > 0.05 in at least one of the BCMs. The list of BCM-shared genes and their classification as shared-variant genes or independent-variant genes are provided in **Supplementary Data 9**.

For pathway enrichment analysis of BCM-shared genes, Ensembl IDs were converted to Entrez IDs (107 genes) using the R packages clusterProfiler (4.20.3) ^79^ and org.Hs.eg.db (3.23.1). Enrichment analysis was performed using clusterProfiler for GO Biological Process terms and ReactomePA (1.56.0)^80^ for Reactome pathways. Multiple testing was corrected using FDR, and terms with an FDR-adjusted p-value < 0.05 were considered significantly enriched. Enrichment results are provided in Supplementary Data 9. For visualization, redundant GO terms were removed based on semantic similarity (cutoff = 0.5).

To assess whether the observed enrichment exceeded that expected for genes prioritized in only one BCM, we conducted 1,000 permutation-based enrichment analysis. In each iteration, a random set of 107 genes was sampled from the pool of genes prioritized in only one BCM, and enrichment analysis was repeated using the same parameters. An empirical p-value was calculated as the proportion of permutations in which the number of significantly enriched pathways was equal to or greater than the one identified for BCM-shared genes (19 pathways).

### B-cell model cell lines characterization

#### Cell culture

NALM6 cells were obtained from the DSMZ biobank and cultured in RPMI 1640 Medium supplemented with GlutaMAX (Thermo Fisher Scientific, 61870044), 10% fetal bovine serum (FBS; Gibco, A5256701), and 1× penicillin-streptomycin (PS; Linus, L0018-100). RS4;11 and SEM cells were obtained from the laboratory of Dr. Lisa Russell (Newcastle University) and cultured in α-MEM supplemented with GlutaMAX (Gibco, 32561029) and IMDM (Gibco, 21980032), respectively. Both media were supplemented with FBS and 1× PS at final concentrations of 20% and 10%, respectively, using the same products described above. Lymphoblastoid cell lines (LCLs) were obtained from the laboratory of Dr. Esteban Ballestar (Josep Carreras Leukaemia Research Institute) and maintained in RPMI 1640 Medium supplemented with GlutaMAX, 10% FBS, and 1× PS. All cell lines were cultured at 37°C in a humidified atmosphere containing 5% CO□ and passaged every 2–3 days, maintaining a cell density of 0.3–0.5 × 10□ cells/ml. Cells were routinely tested for mycoplasma contamination and confirmed to be mycoplasma-negative before experimental use.

#### Multi-omics data generation

Omics datasets were generated using an analytical pipeline adapted from the framework previously established to generate the in vivo gene regulatory roadmap of human B-cell differentiation^23^. This approach ensured methodological consistency and facilitated direct comparisons between healthy B-cell developmental stages and the corresponding cellular models. Detailed information on the reagents and oligonucleotides sequences used in this study are provided in **Supplementary Data 4**.

### CUT&RUN

For each profiled histone post-translational modification (PTM), 200,000 cells were harvested in low-binding 1.5 mL tubes. CUT&RUN was performed as described in the original protocol^81^ with the modifications detailed below. pAG-MNase was produced in-house by the Protein Science Facility (Karolinska Institute) and used at a working concentration of 700 ng/ml. No *E. coli* spike-in DNA was included. The following antibodies were used to profile different histone PTMs: α-H3K27ac (Diagenode, C15410196), α-H3K27me3 (Diagenode, C15410195), α-H3K4me1 (Diagenode, C15410194), α-H3K4me3 (Diagenode, C15410003), and α-H3K9me3 (Diagenode, C15410193). α-IgG (Diagenode, C15410206) was used as a negative control. Following chromatin digestion and DNA release, DNA fragments were purified using the ChIP DNA Clean & Concentrator (Capped Columns) (Zymo Research, D5205). Purified DNA was used directly for library preparation and amplification using the KAPA HyperPrep Kit (Roche, 07962363001) and Illumina TruSeq adapters, according to the manufacturer’s instructions. Adapters and PCR primers were synthesized by Integrated DNA Technologies (IDT); their sequences are provided in **Supplementary Data 4**. CUT&RUN libraries were amplified using 11 PCR cycles, purified with 1× CleanNGS beads, quantified, and subjected to paired-end (PE) sequencing as described below.

### ATAC-seq

Recombinant Tn5 transposase was obtained from the Protein Sweden Facility (Karolinska Institute) and stored at −80°C. Upon first use, glycerol was added to the protein stock to a final concentration of 40%, and the working stock was stored at −20°C. Mosaic-end (ME) adapter oligonucleotides (Tn5MErev/Tn5ME-A and Tn5MErev/Tn5ME-B) were annealed as previously described^82^ by mixing equimolar amounts of complementary oligonucleotides in annealing buffer (10 mM Tris-HCl, pH 8.0, 50 mM NaCl and 1 mM EDTA) to a final concentration of 50 µM for each adapter duplex. Annealing was performed by heating to 95°C for 5 min, followed by gradual cooling to 25°C at a rate of 0.1°C/s. Tn5 transposase was loaded by combining the annealed ME adapters (2 µM each in the final loading reaction) with Tn5 protein, glycerol and 2× loading buffer (100 mM HEPES, 200 mM NaCl, 0.2 mM EDTA, 0.2% Triton X-100, 2 mM DTT and 20% glycerol). The reaction was incubated at 25°C for 1 h to allow adapter loading. The resulting loaded Tn5 complexes were pooled and aliquoted following successful assessment of transposase activity. For ATAC-seq, 100,000 cells were harvested in low-binding 1.5 ml tubes, and the assay was performed as previously described^83^. In short, after cell lysis, transposition was performed using loaded Tn5 at a final concentration of 0.328 µM for 30 min at 37°C. The transposition reaction was subsequently stopped, and the resulting DNA fragments were purified using the DNA Clean & Concentrator-5 Kit (Zymo Research, D4013). Purified DNA was then amplified using the Nextera XT Index Kit v2 Set A (Illumina, FC-131-2001) and NEBNext Ultra II Q5 2× Master Mix (New England Biolabs, M0544S), following the manufacturer’s instructions. ATAC-seq libraries were amplified using 7 PCR cycles, purified using 1× CleanNGS beads, quantified and PE sequenced as described below.

### RNA-seq

Total RNA was extracted from 250,000 cells using the RNeasy Mini Kit (Qiagen, 74104), according to the manufacturer’s instructions. RNA concentration and integrity were assessed using an Agilent 2200 TapeStation system with RNA ScreenTape (Agilent Technologies, 5067-5576). Only samples with an RNA integrity number equivalent (RINe) ≥7 were selected for library preparation. RNA samples were subsequently sent to Novogene for mRNA library preparation using the TruSeq Stranded mRNA Library Preparation Kit (Illumina). Sequencing was performed as described below.

### Low-input Capture Hi-C (liCHi-C)

To identify interactions between gene promoters and distal regulatory elements, low-input Capture Hi-C (liCHi-C) was performed using 2 million cells harvested in low-binding 1.5 ml tubes, following the previously described protocol^24,25^. Briefly, cells were fixed with 2% formaldehyde (Thermo Fisher Scientific, 28908) for 10 min to preserve chromatin interactions, then quenched with glycine. Cells were then lysed to isolate nuclei, and chromatin was digested overnight at 37°C using HindIII (New England Biolabs, R0104T). The resulting DNA ends were filled in using DNA Polymerase I, Large (Klenow) Fragment (New England Biolabs, M0210L) and biotin-14-dATP (Invitrogen, 19524-016), thereby labelling the restriction fragment ends. The DNA fragments were subsequently ligated using T4 DNA ligase (Invitrogen, 100004917) to join fragments that were in close proximity within the nucleus. Following overnight decrosslinking with Proteinase K (Thermo Fisher Scientific, EO0491), DNA was purified and sonicated (Covaris, 520045) to generate smaller fragments. DNA ends were then repaired, and biotin-labelled fragments were isolated using Dynabeads MyOne Streptavidin C1 beads (Thermo Fisher Scientific, 65002). The captured DNA was subjected to dATP-tailing and adapter ligation, followed by PCR amplification (7–8 cycles). To allow for multiplexing, the library preparation was adapted to use the SureSelectXT Target Enrichment System for the Illumina Platform (Agilent Technologies, G9611A/G9611B). The amplified library was purified using CleanNGS beads to remove fragments of unsuitable sizes. For promoter-specific enrichment, the library was hybridized with 37,608 custom biotinylated RNA probes (120 nucleotides each) targeting 22,076 promoter-containing HindIII restriction fragments. These fragments corresponded to 18,202 protein-coding genes according to Ensembl v75. Following hybridization, probe-bound DNA fragments were captured using Dynabeads MyOne Streptavidin T1 beads (Thermo Fisher Scientific, 65602). After washing to remove non-specifically bound DNA, the enriched library underwent a final PCR amplification (4 cycles), 0.9x CleanNGS beads purification and was subjected to PE sequencing as described below.

### Libraries Quality Control and Sequencing

The fragment size distribution and concentration were assessed by automated electrophoresis using D1000 and D5000 DNA ScreenTape assays (Agilent Technologies, 5067-5582 and 5067-5588, respectively), or their high-sensitivity equivalents (Agilent Technologies, 5067-5584 and 5067-5592, respectively), on an Agilent 2200 TapeStation. Library quality criteria were based on those previously described in the literature for CUT&RUN^81^, ATAC-seq^83^ and liCHi-C^25^. All libraries were sequenced by Novogene (United Kingdom) using an Illumina HiSeq X platform with 150 bp PE reads. Sequencing depths were set at a minimum of 250 million PE reads for ATAC-seq, 30 million for CUT&RUN, 400 million for liCHi-C, and 40 million for RNA-seq libraries. The final number of valid reads obtained for each library is provided in **Supplementary Data 4**.

### Multi-omics data processing

Omics datasets were processed using an analytical pipeline adapted from the framework previously established to generate the *in vivo* gene regulatory roadmap of human B-cell differentiation^23^. Library statistics for all samples are presented in **Supplementary Data 4**.

CUT&RUN and ATAC-seq reads were processed following ENCODE guidelines. After adapter and quality trimming, reads were aligned to GRCh38.p13 with Bowtie2 (2.5.3)^84^ in very-sensitive local mode. Reads were filtered with Sambamba (1.0.1)^85^ and deduplicated with SAMtools (1.9)^86^. Coverage tracks were generated with deepTools bamCoverage (3.5.5)^87^. For CUT&RUN, H3K27ac peaks were called with MACS2 (2.2.9.1)^88^. ATAC-seq reads were also corrected for the Tn5 insertion offset. Accessible regions were called with HMMRATAC^89^ through MACS3 (3.0.2), and a consensus peak set was defined for each cell line from regions supported by at least two replicates, whether the overlap was partial or complete.

RNA-seq reads were adapter-trimmed with Trim Galore (0.6.10) and aligned to GRCh38.p13 with STAR (2.7.0f)^90^ using ENCODE parameters. Gene-level read-pair counts were obtained with featureCounts (Subread 2.0.6)^91^, with multi-overlapping reads also counted (-O).

liCHi-C reads were processed with HiCUP (0.8.2)^92^ against the GRCh38.p13 genome digested *in silico*. Only unique, valid read pairs with at least one end on a captured restriction fragment were kept. To avoid differences in interaction counts caused by sequencing depth, more complex libraries were down sampled to the mean number of unique valid reads across the cell lines and the roadmap samples²□. Significant interactions were called on merged replicates with CHiCAGO (1.14.0)^93^, using a score of ≥ 5 as the threshold, after replicate concordance had been checked by PCA and hierarchical clustering.

Library quality was assessed as in the roadmap study^23^. This used the ENCODE complexity metrics (NRF, PBC1 and PBC2), fragment length distributions (nucleosome-free and nucleosome patterns for ATAC-seq, a mono-nucleosome peak of about 147 bp for CUT&RUN) and deepTools fingerprint plots for signal enrichment. Libraries that deviated from the expected values were excluded or interpreted with caution.

### Chromatin Segmentation and functional annotation

Chromatin states were defined following the approach used for the Roadmap of Human B-cell Differentiation^23^. Briefly, we trained a 15-state ChromHMM model on CUT&RUN profiles for five histone marks (H3K4me1, H3K4me3, H3K27ac, H3K27me3 and H3K9me3) across nine B-cell differentiation stages (hematopoietic stem and progenitor cells, prepro B-cells, progenitor B-cells, precursor B-cells, immature/transitional B-cells, naïve B-cells, germinal center B-cells, memory B-cells and plasma cells). Broad marks were binarized from BAM files and narrow marks from peak calls. The resulting states were then given biologically meaningful labels based on their emission probabilities.

Here, we applied this pretrained model to the cell lines with ChromHMM (1.24)^94^. H3K4me1, H3K4me3, H3K27me3 and H3K9me3 were binarized directly from the merged BAM files with the BinarizeBam function. Due to higher background noise, H3K27ac was binarized with the BinarizeBed function from peaks called with MACS2 (2.2.9.1)^88^. For each cell line and chromosome, the binary files for all five marks were merged into one matrix with one column per mark. The pretrained Roadmap model was then applied to these matrices with the MakeSegmentation and MakeBrowserFiles functions to produce genome-wide segmentations. The states were labelled with the same chromatin state annotations defined for the roadmap model.

Each cell line’s segmentation was then combined with its own HMMRATAC ATAC-seq peaks. Chromatin segments were split at the boundaries of overlapping ATAC-seq peaks using a disjoin approach, so that accessible and non-accessible portions of each chromatin state could be told apart.

### TF expression correlation

To compare TF expression between cell lines and primary B-cell populations, lowly expressed genes were excluded before normalization, retaining genes with more than 10 counts in at least three samples. DESeq2-normalized expression values were then calculated, and mean expression was obtained for each cell type. Pairwise similarities in TF expression profiles were assessed using Spearman correlation. Hierarchical clustering was performed using Pearson distance and complete linkage.

### Dual-Luciferase Reporter assays (DLRA)

Enhancer activity was assessed using a DLRA in NALM6, RS4;11, SEM lines, and LCL number 3. **Fig. 3d** provides an overview of the experimental workflow.

#### Vector design

All reporter constructs used the same backbone architecture and were designed to express nanoluciferase (nluc) under the control of a minimal CMV promoter. For each variant, two reporter constructs were generated: one containing the reference allele and one containing the corresponding risk allele. Each construct contained a 301-bp genomic sequence centered on the variant of interest, comprising 150 bp upstream and 150 bp downstream. For variants located within 150 bp of one another, the variants were assessed together in a single construct, with 150 bp of genomic sequence included on either side of the combined variant region. Previously characterized *GATA3* variant rs3824662 was used as a control^95,96^.

A constitutive transfection-control plasmid expressing firefly luciferase (luc2) under the EF1A promoter was included in all experiments to control for differences in transfection efficiency. Three controls were included on each 96-well plate: (i) a negative control consisting of the empty reporter backbone without an enhancer insert, which served as a plate control and was used for normalization between plates; (ii) untransfected cells to assess background luminescence; and (iii) a positive control containing a previously characterized immunoglobulin heavy-chain (IGH) enhancer sequence as described by^97^. All reporter plasmids were synthesized by VectorBuilder. The sequences and genomic coordinates of all constructs are provided in **Supplementary Data 3.**

#### Nucleofection

Cells were transfected by nucleofection using the 4D-Nucleofector system with X Unit (Lonza). SF buffer and 16-well cuvette strips were used for all cell lines (Lonza, H3V4XC-2032). The CM-137 pulse program was used for LCLs, SEM, and RS4;11 cells, whereas the CV-104 pulse program was used for NALM6 cells. The transfection-control plasmid and experimental reporter plasmid were transfected at a 2:3 ratio. All experimental conditions were assessed using three, six or nine replicates, as indicated (n = 3, n = 6 or n=9).

#### Luminescence measurement and data normalization

Following nucleofection, cells were incubated for 24 h before bioluminescence measurements were performed. Nluc and luc2 activities were measured sequentially from the same cell samples using the Nano-Glo Dual-Luciferase Reporter Assay System (Promega, N1630), according to the manufacturer’s instructions. Briefly, 80 µL of cell suspension was combined with 80 µL of the first substrate to measure nluc activity. Subsequently, 80 µL of the second substrate was added to the same sample to measure luc2 activity. Luminescence was measured in white 96-well plates with transparent bottoms (Merck, CLS3610-48EA) using a bioluminescence plate reader. An integration time of 1 s was used for nluc measurements and 10 s for luc2 measurements. For each sample, enhancer reporter activity was normalized to transfection efficiency by calculating the ratio of nluc to luc2 luminescence (nluc/luc2). Plate-to-plate normalization was performed using the empty reporter backbone included as the negative control on each plate. The resulting normalized reporter activity was used to compare the transcriptional activity of the reference and risk allele constructs. All sequences, results, and metadata can be found in **Supplementary Data 3**. Significant differences between REF and RISK pairs were assessed using two-tailed t-test with unequal variances, corrected with Benjamini–Hochberg for multiple testing for each independent set of variants (B-ALL variants and BCM-shared genes variants).

#### Analysis of chromatin accessibility at risk variants in B-ALL samples

The effect of risk alleles on chromatin accessibility was assessed using ATAC-seq data from 156 B-ALL patients. Genotypes at the variants selected for validation were inferred directly from ATAC-seq reads. Sequencing information at the variant position was extracted from filtered and deduplicated BAM files using the mpileup command from SAMtools. Only canonical nucleotides (A, C, G and T) with a base quality score > 20 were conserved. For each variant, patients with number of reads < 20 or a mean base quality score < 20 were excluded.

Patients were classified according to the frequency of reads supporting the risk allele relative to the total number of quality-filtered reads. Samples with a risk allele frequency ≤0.20 were classified as homozygous for the non-risk allele (ref/ref), whereas those with a frequency ≥0.80 were classified as homozygous for the risk allele (risk/risk). Samples with intermediate risk allele frequencies (0.20 - 0.80) were classified as heterozygous (ref/risk).

Only variants with at least four patients in each of the three genotype groups (ref/ref, ref/risk and risk/risk) were retained for downstream analysis. To assess chromatin accessibility at each candidate variant, read counts overlapping the variant position were normalized to the total number of reads mapping to active enhancers across early B-cells and expressed as counts per million (CPM). Differences in normalized read counts between genotype groups were assessed using one-sided Wilcoxon rank-sum tests.

#### Analysis of ERG intragenic deletions

Variant-array-derived DNA copy number (CN) profiles and RNA-seq HTSeq gene-level counts were obtained for a cohort of 1,988 B-ALL patients from the St. Jude Cloud (**Supplementary Data 10**). To identify patients with deletions on the *ERG* intragenic active enhancers, we identified patients exhibiting a log2 CN ratio below -0.43 in the absence of additional significant local CN alterations (n = 12). These patients were subsequently matched to their corresponding RNA-seq expression data.

To assess the transcriptional consequences associated with *ERG* deletions, 20 independent random subsets of 12 patients without CN loss at the *ERG* were generated as reference groups. Differential gene expression analysis was performed using DESeq2 (1.48.2), comparing the 12 patients carrying *ERG* deletions against each of the 20 randomly selected reference groups. To assess the overall statistical significance of differential expression across the permutations, Fisher’s test was applied using the poolr R package (1.2.0), with an effect size cut-off of 1.

### RNA-seq expression in B-ALL samples

To assess the expression of candidate genes in primary B-ALL samples in **Supplementary Figure 9b and e**, publicly available RNA-seq data from^95^ was downloaded under GEO accession number GSE161501. The dataset comprised 19 B-ALL samples, including 11 hyperdiploid, 6 *ETV6-RUNX1* and 2 *DUX4/ERG* samples. RNA-seq data were processed as described in Multi-omics processing section.

### Epigenome browser data visualization

Gene landscape profiles were generated using an in-house script based on the Gviz R package (1.56.0)^98^. For each example gene, all promoter interactions and CHiCAGO interaction outputs were displayed. To enable consistent comparison across cell types, scale limits for each omics dataset were set equally across cell types. RNA-seq, ATAC-seq, and CUT&RUN profiles for all histone marks were visualized from BigWig files, applying a smoothing method to improve clarity. For gene tracks, all transcripts of a given gene were collapsed into a single fragment spanning the entire gene region, aggregating all transcript coordinates, except for *ERG* gene, for which the main transcript ENST00000288319.12 was displayed

### Statistics Reporting

The statistical tests used are specified in the corresponding figure legends or in the dedicated Methods section. Statistical significance is indicated as follows: p-value < 0.05 (*), p-value < 0.01 (**), and p-value < 0.001 (***). P-values, when not reported in the corresponding figures, are provided in the respective Supplementary Data Tables. All box plots in this study show the median (central line) and interquartile range (box limits). Whiskers extend to 1.5 times the interquartile range.

## Data availability

The raw omics data generated in this study have been deposited in the Gene Expression Omnibus (GEO) under accession [pending]. Any other data supporting the findings of this study are available from the corresponding author upon reasonable request. GWAS datasets for B-cell malignancies were obtained from the corresponding study authors under data transfer agreements, except for the publicly available UK Biobank Lymphoma dataset that was obtained from UK Biobank - Neale Lab (UK Biobank, n.d.; http://www.nealelab.is/uk-biobank) under the accession ID C_LYMPHOMA. Summary statistics for IMD and non-immune traits used as controls were downloaded from the GWAS Catalog NHGRI-EBI as detailed in **Supplementary Data 10**. Raw ATAC-seq data from B-ALL patients were obtained from the NCBI database under accession number PRJNA940132. A comprehensive list of all the publicly available datasets used in this study, including all epigenetic and transcriptomics datasets, is provided in **Supplementary Data 10**.

## Code availability

The epiCOGS framework is available at the GitHub repository https://github.com/PaulaLopezMarti/epiCOGS.git. All analyses done in the present article are accessible in the GitHub repository https://github.com/JavierreLab/BCM_epiCOGS.git.

## Acknowledgements

We gratefully acknowledge the InterLymph Consortium (https://interlymph.org), Dr. Björn Nilsson, Dr. Richard Houlston, Dr. Alyssa Clay-Gilmour and the Cancer Genomics team at ICR for generating and sharing the GWAS data. We also thank Dr. Elena Vigorito, Dr. Guillermo Reales, Dr. Mikhail Spivakov, Dr. David Torrents, Dr. Lisa J. Russell and the members of the Javierre Group for their valuable discussions.

This work was supported by the La Caixa Banking Foundation (LCF/PR/HR23/52430008), the CRIS Cancer Foundation through its Excellence Program (grant PR_EX_2024-02), FEDER/Spanish Ministry of Science and Innovation (PID2021-125277OB-I00 and PID2024-160547NB-I00), the Deutsche José Carreras Leukämie-Stiftung (DJCLS 18 R/2023) and the 2024 Bilateral Grant of the European Hematology Association. InterLymph is supported by NCI grant 1U01CA257679. PL-M is funded by a FPU fellowship (FPU20/03798 and EST24/00286); TR-F by AECC-Talent-HORIZON-MSCA-COFUND (GA101081298*/*TALEN246598ROBE); JM-M by a FPI fellowship (PREP2024-002794 MICIU/AEI/10.13039/501100011033/FSE+); LT-D by an FPI fellowship (PRE2019-088005); GM by CarrerasPathfinders-HORIZON-MSCA-2022-COFUND-Doctoral (GA 101126688); AN-A by the FEDER/Spanish Ministry of Science and Innovation (FPI fellowship PRE2022-102463) and BMJ by the Spanish Health Institute Carlos III (CP22/00127). The DISCOVeRY-BMT cohorts were supported by NIH/NHLBI R01 grant HL102278, and the patients and samples are from the Center for International Blood and Marrow Transplant Research (CIBMTR; www.cibmtr.org). The funders had no role in the study design, data collection, analysis or interpretation, the writing of the article, or the decision to submit it for publication.

## Institutional Review Board Statement

The study was conducted according to the guidelines of the Declaration of Helsinki.

## Author Contributions

PL-M, TR-F, CW, and BMJ led the project and designed the research, integrating advice from the other co-authors. PL-M led the development of computational frameworks under the supervision of CW and BMJ. PL-M, LT-D, RdH-B, AN-A, and GM performed the data analysis. TR-F led the experimental work under the supervision of BMJ. TR-F, MC, JM-M, BV, LF-E, MP, and SW conducted the experiments. BC provided clinical feedback; DS provided functional guidance, and AV provided computational guidance. BMJ secured funding. PL-M and BMJ wrote the manuscript with support from TR-F, LT-D, RdH-B, and LF-E. All authors reviewed and approved the final manuscript.

---

**Supplementary Fig. 1.**
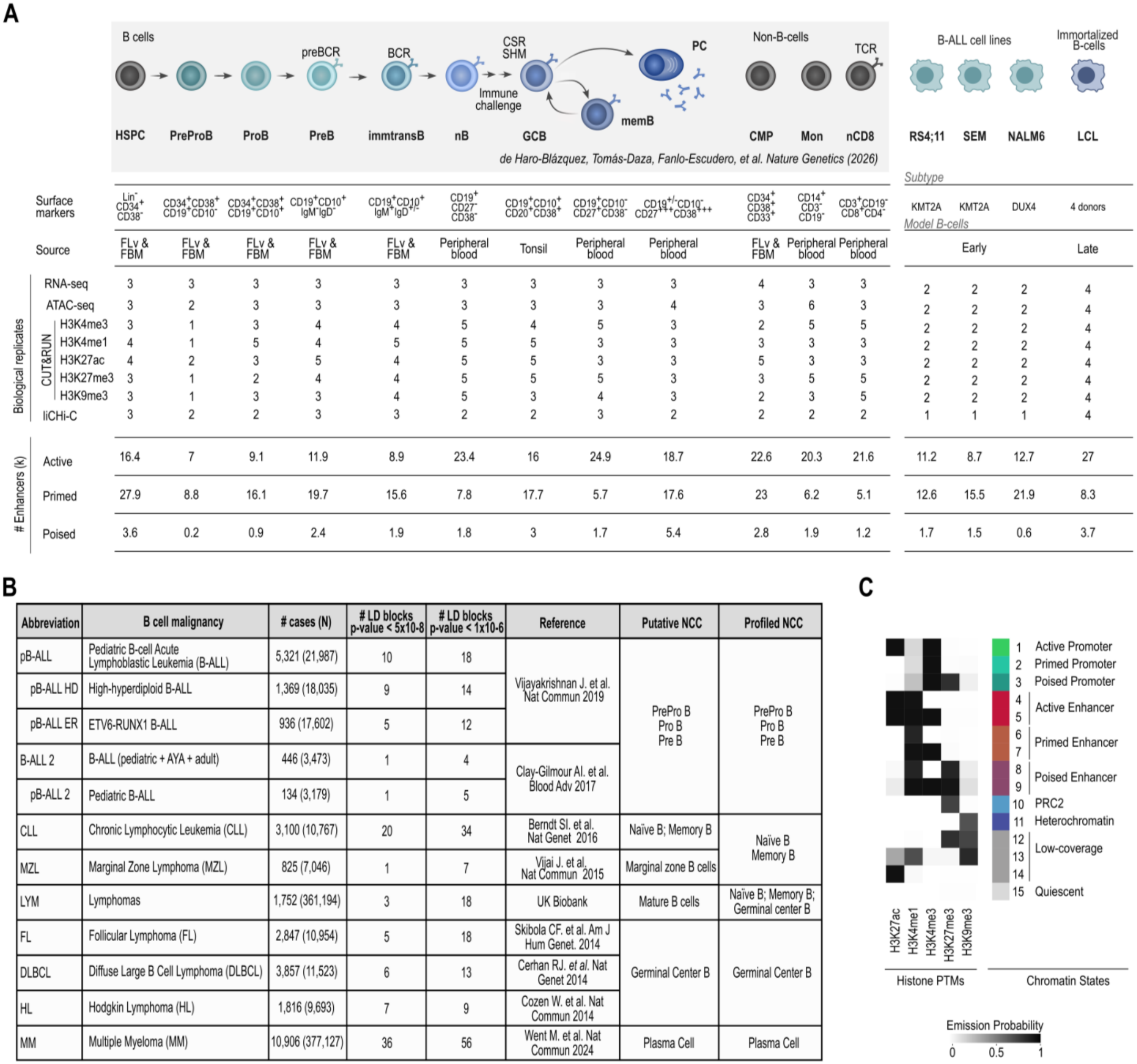
**(A)** The table summarises the multi-omics datasets analysed across the healthy B-cell differentiation trajectory (HSPC to PC) and immune non-B-cell populations (CMP, Mon and nCD8)^23^. The same omics techniques (RNA-seq, ATAC-seq, CUT&RUN and liCHi-C) were used to profile three B-ALL cell lines (RS4;11, SEM and NALM6) and lymphoblastoid cell lines (LCLs), which serve as models of early and later stages of B-cell differentiation, respectively. For each cell line and omics technique, the table indicates the number of biological replicates generated and the number of identified active enhancers (H3K27ac and H3K4me1), primed enhancers (H3K4me1) and poised enhancers (H3K4me1 and H3K27me3), with open chromatin regions (ATAC-seq peaks) also taken into account in each category. BCR, B-cell receptor; CSR, class-switch recombination; SHM, somatic hypermutation; FLv, Fetal Liver; FBM; Fetal Bone Marrow. **(B)** B-cell malignancies GWAS summary statistics included in this study. Putative normal B-cell counterparts (NCCs) refer to the likely NCCs according to the literature, and profiled NCCs refer to the most closely related cell populations profiled in this study. **(C)** Heatmap illustrating ChromHMM emission probabilities, representing the contribution of individual histone post-translational modifications (PTMs), as profiled by CUT&RUN, to each of the 15 inferred chromatin states.

**Supplementary Fig. 2.**
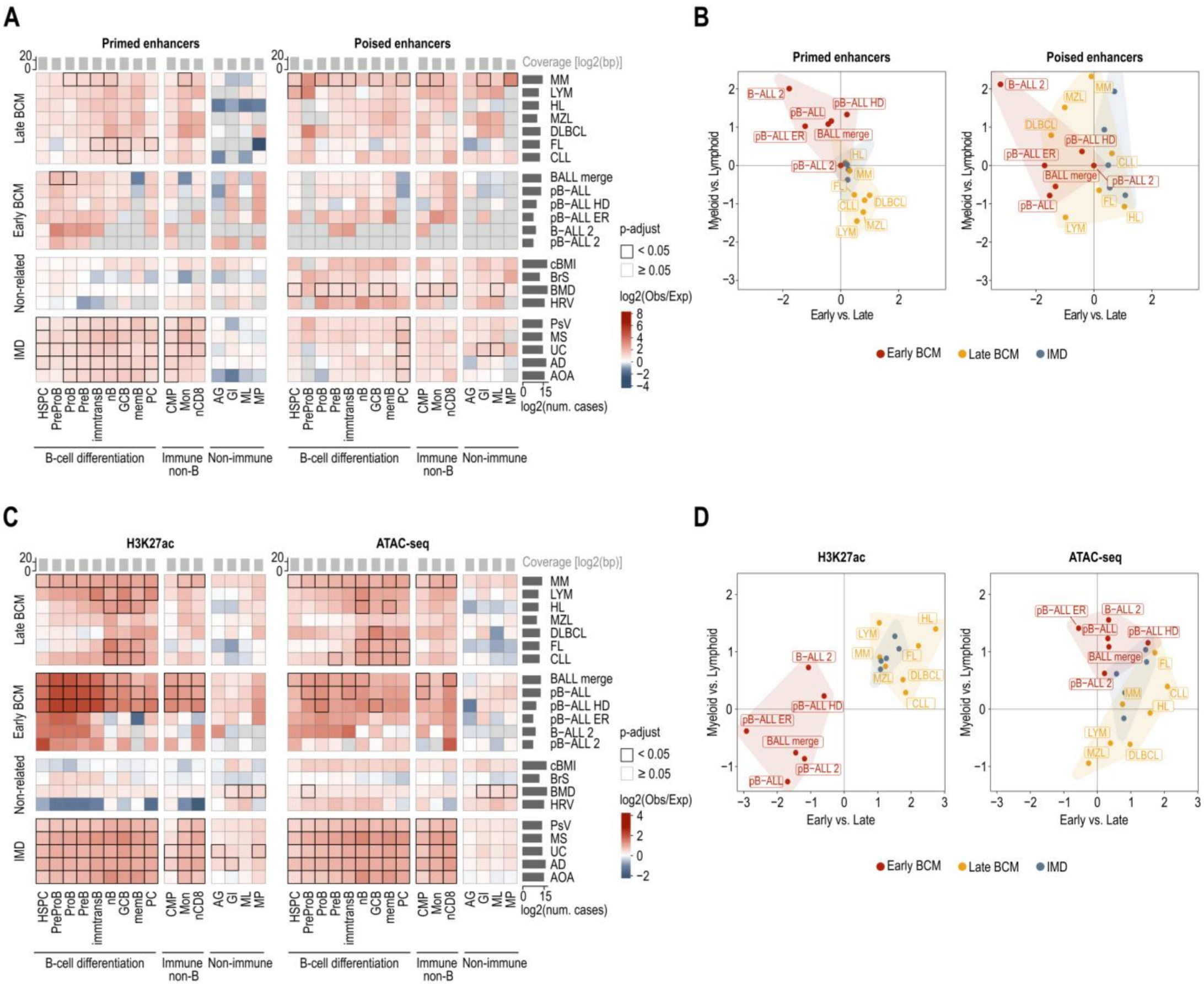
**(A)** GREGOR enrichment analysis of GWAS variants in primed and poised enhancers. See Fig. 1C for annotation definitions and methodological details. **(B)** Fold change comparison of enrichment values based on lineage- and maturation state-specific annotations, for primed and poised enhancers. The x-axis represents the fold change in enrichment for late versus early cell states (late/early), whereas the y-axis represents the fold change in enrichment for lymphoid versus myeloid cell populations (lymphoid/myeloid). **(C)** GREGOR enrichment analysis of GWAS variants in H3K27ac and ATAC-seq peaks. See Fig. 1C for annotation definitions and methodological details. **(D)** Fold change comparison of enrichment values based on lineage- and maturation state-specific annotations. Results are shown for H3K27ac and ATAC-seq peaks. The x-axis represents the fold change in enrichment for late versus early cell states (late/early), whereas the y-axis represents the fold change in enrichment for lymphoid versus myeloid cell populations (lymphoid/myeloid).

**Supplementary Fig. 3.**
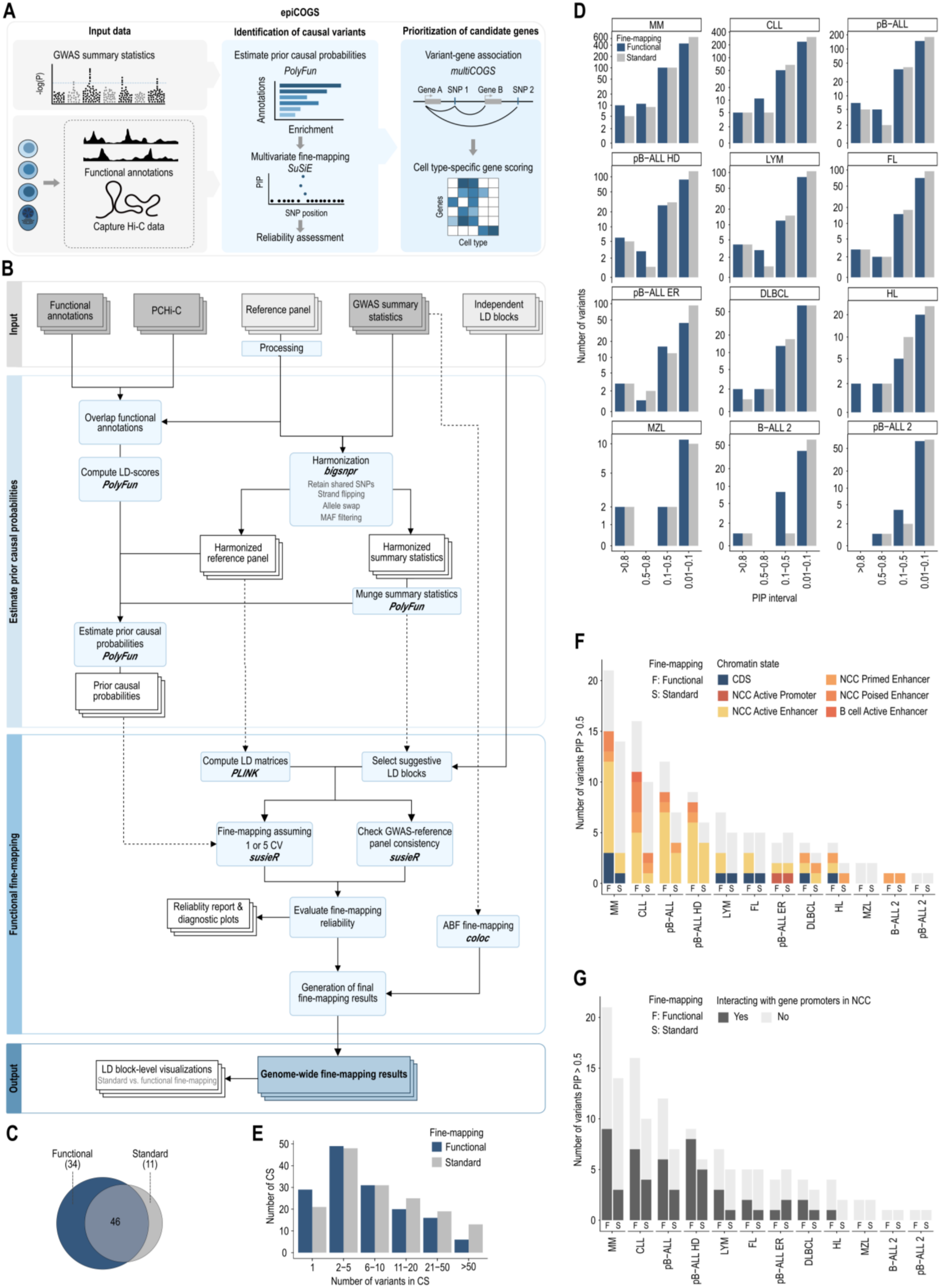
**(A)** Overview of epiCOGs integrative framework. **Left**: Input data consist of GWAS summary statistics, functional genomic annotations and PCHi-C/liCHi-C interactions from disease-relevant cell types. **Middle**: Candidate causal variants are identified through functionally informed fine-mapping, in which PolyFun estimates prior causal probabilities based on the supplied annotations, and SuSiE incorporates these prior to perform multi-variate fine-mapping. **Right**: Fine-mapping results and chromatin interaction data are integrated using the multiCOGS algorithm to derive cell type-specific gene scores and prioritize disease-relevant candidate genes. **(B)** Overview of functionally informed fine-mapping stage implemented within the epiCOGS framework. Input data comprise custom datasets (dark grey), including GWAS summary statistics, functional genomic annotations and PCHi-C/liCHi-C interactions, together with publicly available resources (light grey), including a genotyped reference panel and approximately LD blocks. Blue boxes indicate analytical steps, italicized labels denote the main software tools used, and white boxes represent intermediate or output files. The final output consists of genome-wide fine-mapping results that serve as input for subsequent epiCOGS analyses, together with LD block-level visualizations and quality-control outputs. **(C)** Euler plot showing the number of unique high-confidence variants identified across all GWAS datasets through functional and standard fine-mapping. **(D)** Distribution of fine-mapped variants by PIP interval for each GWAS dataset, comparing functional (blue) and standard (grey) fine-mapping. Related to Fig. 2B. **(E)** Distribution of credible set sizes across all GWAS datasets, comparing functional (blue) and standard (grey) fine-mapping. **(F)** Distribution of high-confidence variants (PIP > 0.5) overlapping the functional annotations used for fine-mapping, shown for each individual GWAS dataset comparing functional (F, left bars) and standard (S, right bars) fine-mapping. Related to Fig. 2D. **(G)** Distribution of high-confidence variants overlapping promoter-interacting regions identified by liCHi-C in the NCC, shown for each individual GWAS dataset comparing functional (F, left bars) and standard (S, right bars) fine-mapping. Related to Fig. 2E.

**Supplementary Fig. 4:**
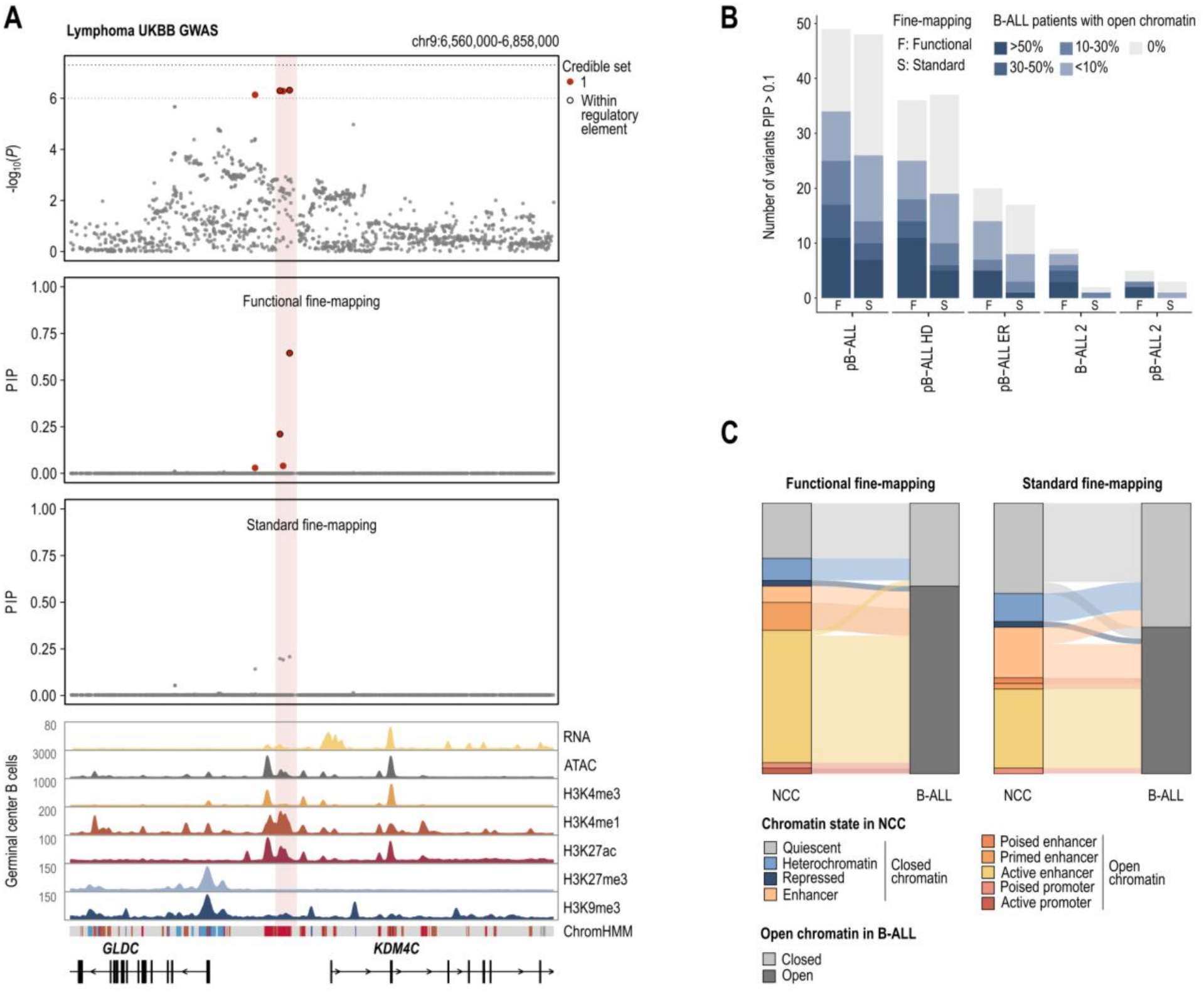
**(A)** Example of improved fine-mapping resolution following functional fine-mapping at the *KDM4C-GLDC* locus in the UK Biobank lymphoma GWAS. Regional association and PIP plots re shown for functional (**top**) and standard (**bottom**) fine-mapping. Variants included in a CS are highlighted in red, while those not included are shown in grey. Black borders indicate variants overlapping B-cell regulatory elements. The regulatory landscape of germinal center B-cells is shown, including RNA expression, open chromatin, histone modifications and ChromHMM states (see **Supplementary** Fig. 1c for the legend). **(B)** Distribution of variants with PIP > 0.1 in B-ALL datasets that overlap ATAC-seq peaks identified in a cohort of 156 B-ALL patients^34^, comparing functional (F, left bars) and standard (S, right bars) fine-mapping. Related to Fig. 2F. **(C)** Alluvial plot showing the distribution of variants with PIP > 0.1 from pediatric B-ALL dataset (pB-ALL) according to their overlap with regulatory elements in the candidate NCCs (PreProB, ProB and PreB) and open chromatin regions identified in at least one B-ALL patient, for functional (left) and standard (right) fine-mapping.

**Supplementary Fig. 5.**
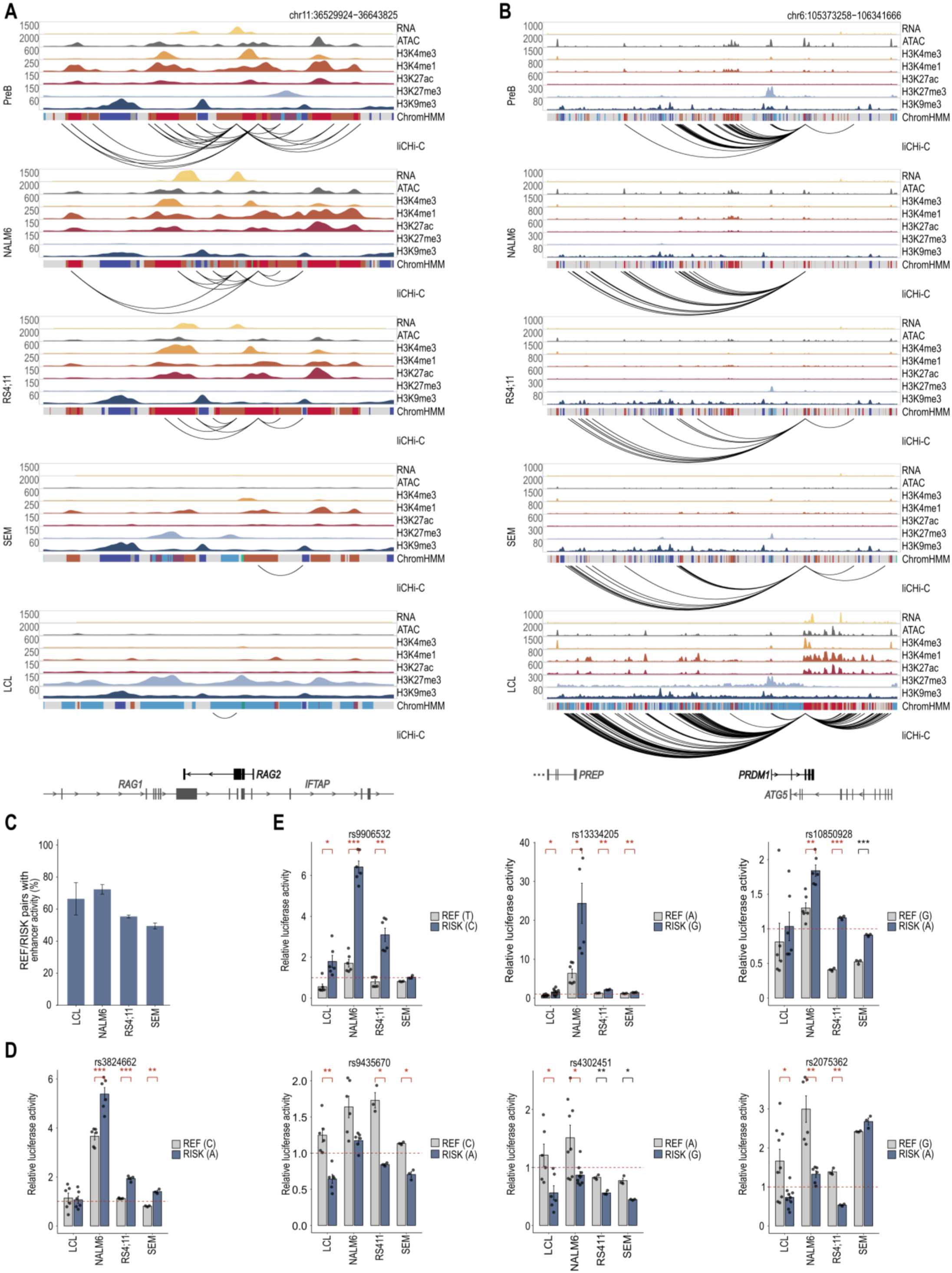
**(A-B)** Regulatory landscape of *RAG2* (A) and *PRDM1* (B) in primary Pre-B cells (**top**) and B-cell line models, including B-ALL cell lines (NALM6, RS4;11 and SEM; middle) and lymphoblastoid cell lines (**bottom**), based on RNA, open chromatin, histone modifications, ChromHMM states (see **Supplementary** Fig. 1c for legend) and liCHi-C data (only interactions originating from the indicated gene promoters are shown). **(C)** Percentage of REF/RISK vector pairs showing enhancer activity above the empty-vector control (fold-change >1) for at least one allele. n=6 (LCL and NALM6), n=3 (RS4;11 and SEM). **(D-E)** Relative luciferase activity of rs3824662 (*GATA3*), a previously validated variant^95,96^ **(D)**, and 6 additional variants: 3 associated with increased enhancer activity (**top**) and 3 associated with decreased enhancer activity (**bottom**) **(E)**. Nano-luciferase activity was normalized to Firefly luciferase activity and to the empty-vector control to account for plate-to-plate variability. Results are shown for the 4 B-cell lines. Asterisks indicate statistically significant differences between REF and RISK alleles (Benjamini-Hochberg-adjusted p-value ≤ 0.05, two-tailed t-test with unequal variances). Only variant pairs showing a significant difference between REF and RISK alleles, with at least one allele exhibiting activity above the empty-vector control, were considered functionally active and are highlighted in red.

**Supplementary Fig. 6.**
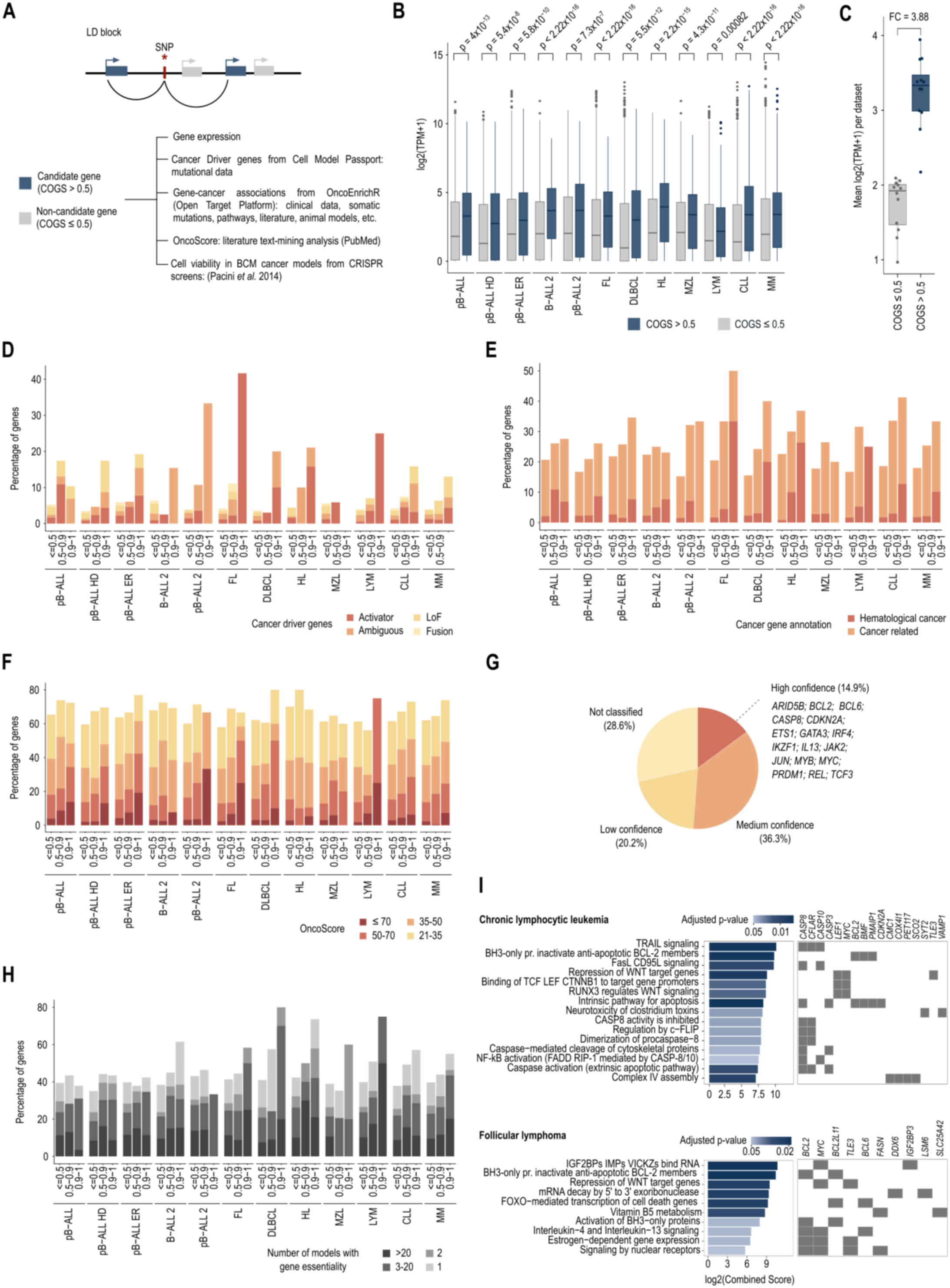
**(A)** *In silico* assessment of biological relevance of epiCOGS candidate genes. Across LD blocks containing at least one prioritized gene, candidate (COGS score > 0.5) and non-candidate (COGS score ≤ 0.5) genes have been compared across multiple external resources. **(B)** Expression of candidate and non-candidate genes, shown as log2-transformed TPM values, across B-cell differentiation trajectory for each GWAS dataset. Statistical significance was assessed using two-tailed Wilcoxon rank-sum test. **(C)** Mean expression of candidate versus non-candidate genes across all cell populations for each GWAS dataset, expressed as log2-transformed TPM values. **(D)** Percentage of cancer driver genes and their mode of action according to the Cell Model Passport, stratified by COGS score and GWAS dataset. Loss of function, LoF. **(E)** Percentage of genes associated with cancer and hematological malignancies according to OncoEnrichR, stratified by COGS score and GWAS dataset. **(F)** Distribution of OncoScore values by COGS score and GWAS dataset. **(G)** Classification of BCM candidate genes according to the strength of oncogenic evidence. **(H)** Distribution of genes according to the number of BCM cell models in which they are classified as essential (loss-of-function score <-1), according to DepMap. **(I)** Top 15 enriched Reactome pathways for the CLL and FL datasets. Barplots color indicates FDR-adjusted p-value, and the y-axis represents the combined enrichment score provided by Enrichr (log₂-transformed). Heatmaps on the right show the candidate genes contributing to the enrichment of each pathway.

**Supplementary Fig. 7.**
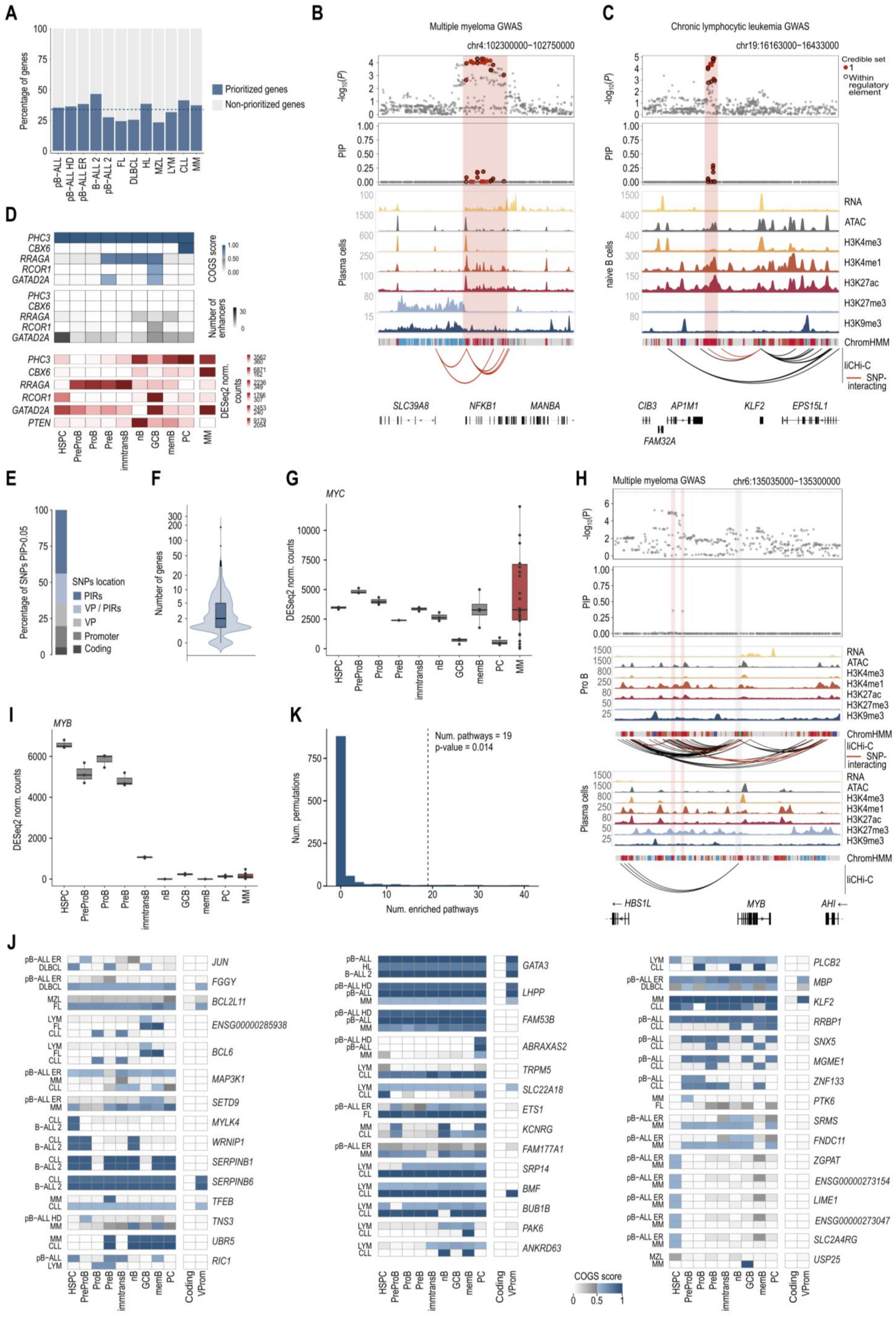
**(A)** Percentage of prioritized genes among all variant-gene associations considered by the epiCOGS framework for each GWAS dataset. The dashed line indicates the mean across datasets. **(B-C)** Regional association and PIP plots for the *NFKB* locus in MM (B) and *KLF2* lcous in CLL (C) with its regulatory landscape in plasma cells and naïve B-cells, respectively, according to RNA, open chromatin, histone modifications, ChromHMM states (see **Supplementary** Fig. 1c for legend) and liCHi-C data. Variants included in a credible set are highlighted in red, while those not included are shown in grey. Black borders indicate variants overlapping B-cell regulatory elements. **(D)** Prioritization of candidate genes involved in the regulation of *PTEN* transcription in the MM dataset, including *PHC3*, *CBX6*, *RRAGA*, *RCOR1* and *GATAD2A*. The upper heatmap shows COGS scores for individual cell types along the B-cell differentiation trajectory. The middle heatmap shows the number of active enhancers interacting with each candidate gene. The bottom heatmap shows mean gene expression values (DESeq2-normalized counts) along B-cell differentiation (**left**) and MM primary samples (**right**). *PTEN* expression is included as a reference for comparison. **(E)** Distribution of variants (PIP > 0.05) according to their genomic location relative to their target genes, classified as coding, promoter (-1000+200bp from gene TSS), virtual promoter (VP, restriction fragment and their adjacent fragments) or promoter-interaction regions (PIRs). **(F)** Distribution of the number of intervening genes between each variant and its prioritized target gene. **(G)** Gene expression expressed as DESeq2-normalized counts of *MYC* along the B-cell differentiation trajectory and in MM primary samples. **(H)** Regional association and PIP plots for the *MYB* locus in MM with its regulatory landscape in ProB and plasma cells according to RNA, open chromatin, histone modifications, ChromHMM states (see **Supplementary** Fig. 1c for legend) and liCHi-C data. Variants included in a credible set are highlighted in red, while those not included are shown in grey. Black borders indicate variants overlapping B-cell regulatory elements. **(I)** DESeq2-normalized gene expression counts of *MYB* along the B-cell differentiation trajectory and in MM primary samples. **(J)** Heatmap of COGS scores for BCM-shared genes prioritized through LD-independent variants. Only protein-coding genes are shown. COGS scores are displayed for individual cell types, as well as for the coding and virtual promoter components. **(K)** Distribution of the number of enriched pathways across 1,000 permutations, each based on a random sample of genes prioritized in only one BCM. The dashed line represents the number of enriched pathways identified for the BCM-shared genes.

**Supplementary Fig. 8.**
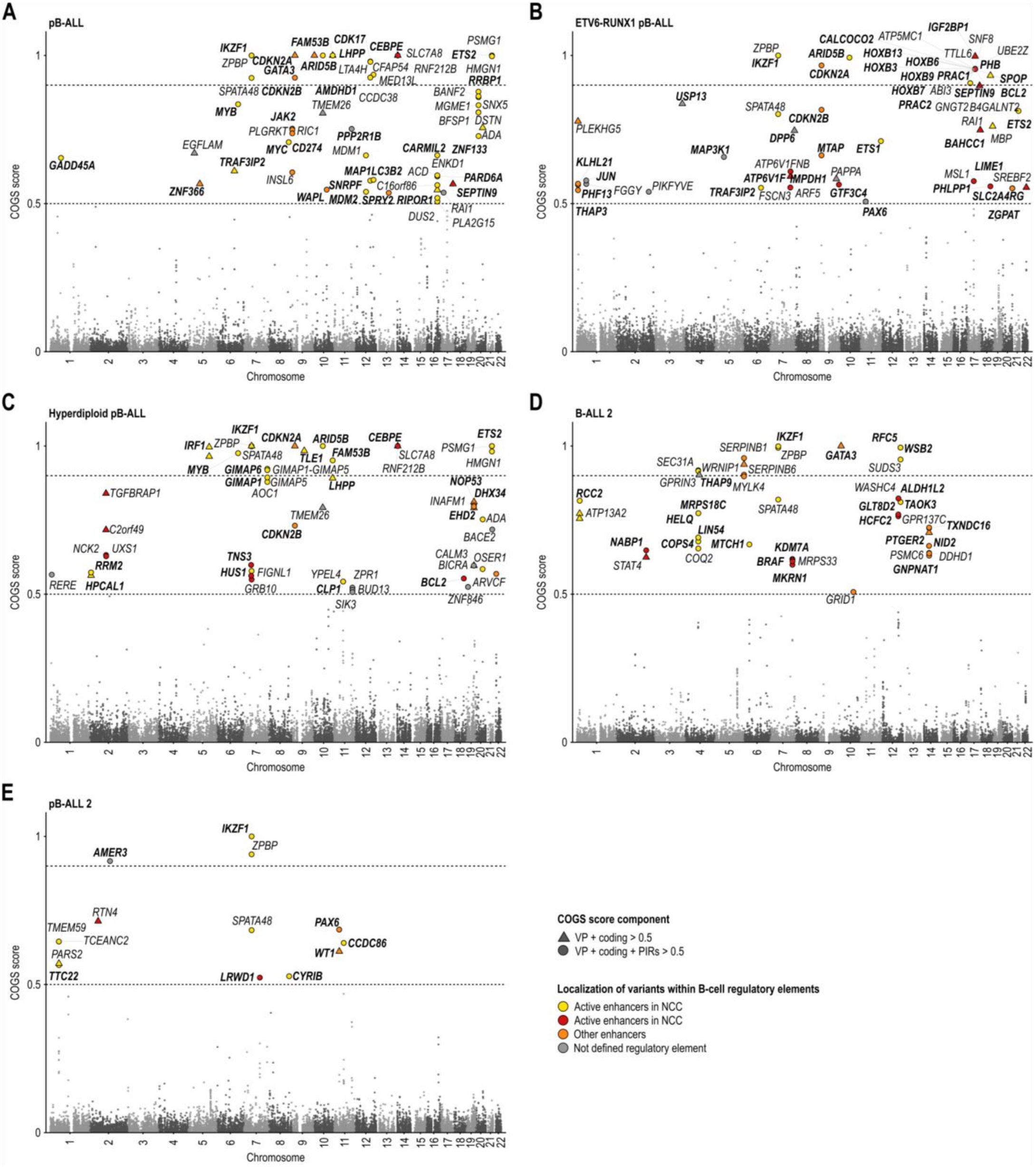
**(A-E)** Manhattan plots of COGS score for genes in five B-ALL GWAS datasets: pB-ALL **(A)**, ETV6-RUNX1 pB-ALL **(B)**, Hyperdiploid pB-ALL **(C)**, B-ALL 2 **(D)** and pB-ALL 2 **(E)**. Dashed lines represent the COGS threshold for candidate genes (0.5) and for highly-prioritized candidate genes (0.9). COGS scores were computed using epiCOGS for B-cells from HSPC to PreB cell stages. Triangles indicate genes prioritized exclusively through coding variants or variants located within virtual promoters (VP), whereas circles indicate genes requiring additional variants located in promoter-interacting regions (PIRs) to exceed the COGS score prioritization threshold. Dot color indicates the regulatory annotation of associated variants (PIP > 0.05), assigned hierarchically as active enhancers in the NCC, active promoters in the NCC, other enhancer states or enhancers defined in HSPCs, or variants not assigned to any of these categories. Only protein-coding genes are shown. Candidate genes are labelled using their common gene symbols; genes without a common symbol are not labelled.

**Supplementary Fig. 9.**
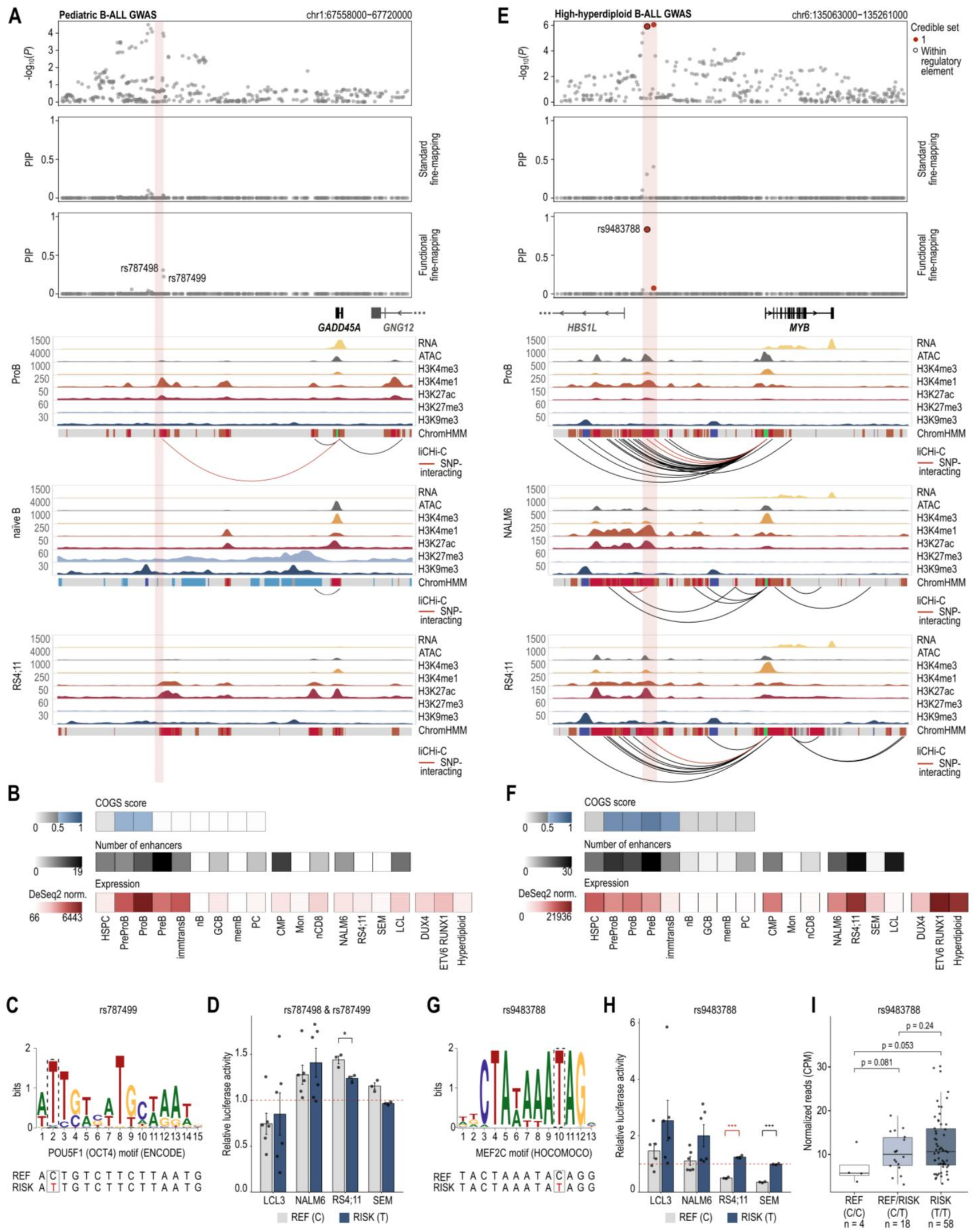
Assessment of *GADD45A* **(A-D)** and *MYB* **(E-H)** locus variant effects in the B-ALL context. **(A,E)** Regional association plots of the *GADD45A* locus in the pB-ALL GWAS dataset **(A)** and the *MYB* locus in the hyperdiploid pB-ALL dataset **(E)**. From top to bottom, plots show regional association plots, PIPs from standard and from functional fine-mapping. Variants are colored according to the credible sets identified by functional fine-mapping, with black outlines indicating overlap with a regulatory element. Tracks below represent the position of the prioritized variants and the somatic deletions regions detected in B-ALL patients. The lower tracks show the regulatory landscape of proB and naïve B cells, as well as of the B-ALL cell lines RS4;11 and SEM, according to RNA, open chromatin, histone modifications, ChromHMM states and liCHi-C data. **(B,F)** Prioritization of candidate genes *GADD45A* **(B)** and *MYB* **(F)**. The upper heatmap shows COGS scores across individual cell types along the B-cell differentiation trajectory. The middle heatmap shows the number of active enhancers interacting with each candidate gene along B-cell differentiation (**left**), non-B immune control cell types (**middle**) and model cell lines (**right**). The bottom heatmap shows mean gene expression levels (DESeq2-normalized counts) along B-cell differentiation (**left**), non-B immune control (**middle**), and primary B-ALL samples for *DUX4*, *ETV6-RUNX1* and hyperdiploid subtypes (**right**). **(C,G)** TF-binding motifs disrupted by the fine-mapped variants rs787499 **(C)** and rs9483788 **(G)**. Sequences at the bottom show the corresponding genomic sequence, with risk alleles highlighted in red. **(D,H)** Relative luciferase activity for indicated REF/RISK pairs associated with *GADD45A* **(D)** and *MYB* **(H)**. Nano-luciferase activity was normalized to Firefly-luciferase activity and to the empty-vector control to account for plate-to-plate variability. Results are shown for the four B-cell lines. Asterisks indicate significant differences between REF and RISK alleles (Benjamini-Hochberg-adjusted p-value ≤ 0.05, two-tailed t-test with unequal variances). Only variant pairs showing a significant difference between REF and RISK alleles, with at least one allele exhibiting activity above the empty-vector control, were considered functionally active and are highlighted in red. **(I)** ATAC-seq coverage at rs9483788 in 156 B-ALL patients^34^, stratified by genotype. Normalized read counts are expressed as counts per million (CPM). Genotypes were inferred from ATAC-seq reads based on read coverage of the reference and risk alleles (see **Methods**). P-values were calculated using one-tailed Wilcoxon rank-sum test.

